# Comprehensive Characterization of the Brain Endothelial Cell Surface Proteome Identifies Putative Next Generation Brain Delivery Targets

**DOI:** 10.64898/2026.12.04.771231

**Authors:** Lingzhi Wu, Michela Borghi, Tatjana Sela, Min Sun, Vanessa Waelchli, Tamara Wirth, Sabrina Golling, Severine Bandinelli, Catherine McKenzie, Martina Pigoni, Chiara Zanini, Claire Simonneau, Roberto Villasenor, Annette Indelokofer, Angelique Augustin, Jens Niewoehner, Urs H. Langen

## Abstract

Harnessing transferrin receptor (TfR) and its transport mechanisms has transformed drug delivery across the blood-brain barrier (BBB). To further improve central nervous system (CNS) specificity and exposure and peripheral safety, next-generation delivery technologies require the identification of novel brain endothelial cell (BEC) receptor targets. However, comprehensive profiling of the BEC “surfaceome” remains technically challenging. Here, we present two complementary approaches that significantly expand the known BEC surfaceome: an optimised *ex vivo* biotinylation workflow combining mouse BEC isolation with hierarchical GO-term clustering hit validation via scRNA-seq, and a novel *in situ* proximity labeling system using a BBB-targeting adeno-associated viral capsid to drive BEC specific labeling in the mouse brain. These combined datasets recover nearly all currently known BEC transporters (e.g. TFR1, CD98hc), uncover hundreds of previously uncharacterised receptors, and identify 131 proteins significantly enriched in the brain compared to peripheral endothelial cells. Validating the abundance of selected surface proteins in the human brain vasculature, we identify Podocalyxin-like protein 1 (PODXL) and confirm its efficient internalisation *in vitro*. We further demonstrate that PODXL-targeting antibodies exhibit prolonged intracellular retention and longer-lasting transcytosis kinetics compared to TfR-based Brainshuttles in 2D and 3D *in vitro* BBB models. Our findings provide a high-resolution surfaceome resource to drive future BBB drug delivery discoveries as demonstrated by the identification of PODXL as a putative next-generation shuttle receptor.

## Introduction

The blood-brain barrier (BBB) is a highly selective structural interface essential for maintaining central nervous system (CNS) homeostasis^1,2^. It is primarily composed of a monolayer of brain endothelial cells (BECs) and forms a functional neurovascular unit with the adjacent pericytes and astrocytic endfeet^3^. BECs rely on a highly specialized repertoire of cell surface proteins to govern molecular transit to and from the brain parenchyma: while ATP-binding cassette (ABC) efflux transporters limit the entry of xenobiotics, solute carrier (SLC) transporters and specialised transcytosis receptors drive the selective uptake of endogenous molecules, providing potential routes for therapeutic delivery. Within the latter category, transferrin receptor (TfR) and its receptor-mediated transcytosis (RMT) pathway have been the most successfully harnessed mechanism to enable CNS delivery of therapeutic molecules and have been clinically validated^4–10^. However, high peripheral expression of TfR1, mainly in the erythroid lineage, leaves substantial room for improvement in the landscape of drug delivery technologies, including superior CNS bioavailability and reduced dose-limiting hematological toxicities, which is primarily encountered with effector-positive platform^11–13^. Identifying novel receptors that are highly enriched in BECs at the BBB, combined with the need for brain cell type-specific or therapeutic cargo-specific delivery, continues to fuel discovery efforts for next-generation brain delivery receptors with improved safety profiles and brain exposure. Amongst these emerging novel candidates, CD98 heavy chain (CD98hc)^14,15^ and insulin-like growth factor 1 receptor (IGF1R)^16,17^ have been demonstrated to increase exposure of therapeutic antibodies in the brain, while alkaline phosphatase (ALPL)^18^ and carbonic anhydrase 4 (CA4)^19^ have been identified as the entry receptors for CNS-targeting viral capsids.

Most studies conducted for receptor discovery in the past relied on whole-cell transcriptomic and proteomic profiling of isolated BECs and brain microvessels from rodents and higher species^13,19–21^, with only a subset of these specifically focusing on profiling the surface proteomic composition of BECs and showing limited depth of protein discovery. Importantly, the added localisation precision given by surface proteomics represents a key aspect in better informing the potential of identified receptors as brain delivery candidates. Available surfaceome datasets for BECs predominantly used the biotin-labeling technology (also referred to as classic biotinylation) to identify surface receptors from *in vitro* human BBB models^23^or biotin perfusion-labelled brain vasculature from the mouse brain^24–26^. As these current proteomic methodologies often lack profiling depth or specificity, the field is increasingly interested in the development of novel technologies to capture and label surface receptors on BECs. Of particular note, a recently established glycocapture approach that labels BEC surface glycoproteins via transcardial perfusion using a mildly oxidising agent^27^, has shown significantly improved labeling efficiency and protein recovery rate from biotin perfusion of the mouse brain. In addition, a novel proximity labeling workflow termed “*in situ* cell-surface proteome extraction by extracellular labeling” (iPEEL) has enabled surface protein profiling *in* native tissues to better preserve the surfaceome landscape without the need to isolate the cell type of interest^28^.

In the present study, aiming to uncover novel RMT-competent receptors with potential drug shuttling capabilities, we systematically mapped the BEC surfaceome by integrating two complementary approaches: 1) classic surface biotinylation across *in vitro* (mouse and human), *in vivo* (mouse), and *ex vivo* (mouse) settings, and 2) *in situ* proximity labeling of the mouse brain vasculature using a novel BEC-tropic adeno-associated BI30 (AAV-BI30)^29^ viral capsid. We then performed hierarchical GO-term clustering for surface protein annotation and protein function categorisation, alongside scRNA-seq validation for BEC specificity, and obtained two datasets that in complementarity recovered nearly all known BEC transporters, in addition to hundreds of novel receptors. Particularly, from our combined datasets we identified a total of 1072 BEC-specific surface proteins, including 131 significantly enriched surface proteins compared to peripheral ECs. From this enriched surfaceome dataset, we then used a rational filtering approach that combined human brain expression validation with literature curation and identified six brain delivery receptor candidates. The list includes podocalyxin-like protein 1 (PODXL), which was shown to mediate antibody endocytosis *in vitro* in human brain endothelial cells^23^. Here we performed head-to-head comparisons with the widely used TfR-targeting Brainshuttle and demonstrated that a PODXL-targeting antibody shows prolonged intracellular retention and superior transcytosis kinetics in *in vitro* human BBB models.

## Results

### *In vitro* surface proteomes of mouse and human BECs reveal species and cell line specific differences

Cell surface biotinylation using sulfo-NHS-SS-biotin (hereafter referred to as classic surface biotinylation) was performed on mouse brain endothelial cell line bEnd.3, human brain endothelial cell line hCMEC/D3 and human iPSC-derived brain endothelial cells (iCE-BEC)^30^ (**Fig. 1A**). Successful cell surface biotinylation was visualised with a fluorescently-labelled streptavidin probe in all cell lines (**Fig. 1B-D**). Biotinylated surface proteins, as exemplified by the BEC-specific surface marker CD31, could be further enriched through an agarose-streptavidin column and eluted for biochemical detection (**Fig. 1E-G**, “Bound” fraction). All proteins detected were identified using the Uniprot reference proteome database. In total, we detected 1248, 993 and 1447 surface proteins in the surface proteomes of bEnd.3, hCMEC/D3 and iCE-BECs, respectively (**Supplementary Table 1**). We further implemented a hierarchical clustering method to identify all relevant “cell surface”/”plasma membrane” cellular component GO terms from Uniprot, and a “surface” flag was assigned to detected proteins by cross-referencing them with these pre-selected GO terms related to cell surface/plasma membrane. A detailed description of “surface” hierarchical clustering is provided in Methods and Materials.

**Figure 1.**
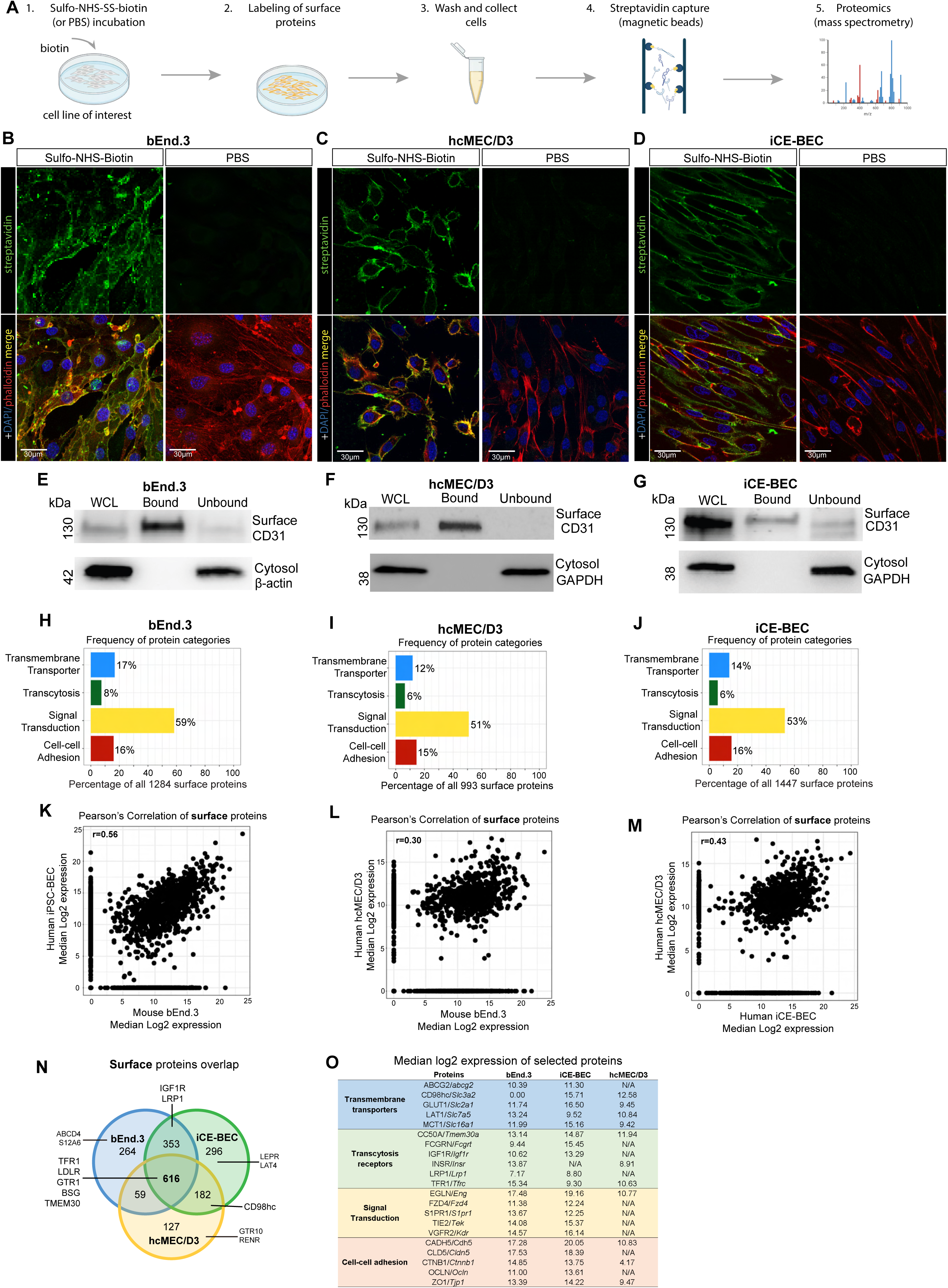
Classic surface biotinylation in brain endothelial cells *in vitro*. **(A)** Schematic of the experimental workflow for classic cell-surface biotinylation. Confluent brain endothelial cells are incubated with Sulfo-NHS-SS-biotin, followed by cell collection, streptavidin-mediated capture of biotinylated proteins using magnetic beads, and analysis via mass spectrometry. **(B–D)** Representative confocal images of **(B)** mouse bEND.3, **(C)** human hCMEC/D3, and **(D)** human iPSC-derived brain endothelial cells (iCE-BEC) following surface biotinylation visualised by streptavidin (green); nuclei are stained with DAPI (blue) and actin filaments with phalloidin (red). PBS-treated cells serve as negative controls. Magnification 63x, scale bar 30μm. **(E–G)** Immunoblot analysis of whole cell lysate (WCL), streptavidin-bead eluate (Bound), and non-biotinylated (Unbound) fractions from **(E)** bEnd.3, **(F)** hCMEC/D3, and **(G)** iCE-BEC lines. The canonical endothelial surface marker CD31 is enriched in the bound fraction, while cytosolic markers (beta-actin or GAPDH) are restricted to the WCL and unbound fractions, confirming surface-specific labeling. **(H–J)** Frequency analysis of surface protein functional categories of interest for **(H)** bEND.3, **(I)** hCMEC/D3, and **(J)** iCE-BEC, percentages of signal transduction, cell-cell adhesion, transmembrane transport, and transcytosis-related proteins are shown. **(K–M)** Pair-wise correlation analyses of median log2 expression of all surface proteins between the three cell types, non-zero Pearson’s correlation coefficients are shown. **(N)** Venn diagram illustrating the protein identity overlap between bEnd.3, hCMEC/D3, and iCE-BEC surface proteomes, examples of shared and exclusive proteins are annotated. Mouse-to-human conversion of protein names/entries account for the discrepancies in the number of surface proteins between (H-J) and (N). **(O)** Median log2 expression of selected surface proteins from bEnd.3, ICE-BEC and hCMEC/D3 to highlight differential protein expression. n=3 independent biological replicates for mass spectrometry proteomic analysis.

To characterise the protein composition of the surface proteomes, we nominated four protein function categories (transmembrane transporter; transcytosis; signal transduction; cell-cell adhesion) to focus our analysis on. The categories are derived from hierarchical clustering of the relevant Gene Ontology “biological process” terms (**Fig. 1H-J**), and rather than assigning a given protein to a specific, mutually-exclusive functional category, the frequency of each category was calculated to more accurately reflect the percentage breakdown of protein functions, provided that each protein is affiliated with multiple biological process terms with very few exceptions. A detailed description of “function categorisation” hierarchical clustering is provided in Methods and Materials. Of all identified surface proteins, signal transduction related proteins showed the highest frequency in all three cell lines (50-60%), followed by cell-cell adhesion molecules (15%-16%); the frequencies of transmembrane transporter and transcytosis related proteins are comparatively lower at 12%-17% and 6%-8% respectively.

Paired correlation analyses of surface protein expression revealed a moderate correlation between mouse and human brain endothelial cells *in vitro* (**Fig. 1K-L**), while the two human BEC lines also only displayed modest correlation (**Fig. 1M**). Protein identity overlap analysis further revealed an overall protein overlap of 616 surface proteins between the three cell types, as well as many surface proteins exclusive to each cell type (**Fig. 1N**). The median abundance of surface proteins representative of the four functional categories are shown in **Fig. 1O**, and differences of surface protein expression are presented as pairwise comparisons in the **Supplementary Table 1**. Unlike bEnd.3 and iCE-BEC cells, many BEC characteristic surface proteins were not detected in hCMEC/D3 cells together with an overall lower abundance, which echoed hCMEC/D3’s smaller protein overlap and lower correlation with the other two cell types. Taken together, we demonstrated the feasibility of an *in vitro* classic surface biotinylation approach in profiling and comparing the surface proteome of brain endothelial cells, while highlighting the similarities and divergences of surface protein compositions across *in vitro* BBB models and between species, including a vast number of surface proteins of the transporter and transcytosis receptor families (Fig. 1O; e.g. TFR1, CD98hc) Thereafter we have extended the classic surface biotinylation approach to profile the surface proteomes of the mouse BECs *in vivo*.

### Surface labeling via *in vivo* biotin perfusion recovers low protein numbers

To identify the mouse BBB surface proteins in an intact neurovascular environment, we performed transcardial perfusion with Sulfo-NHS-SS-biotin to biotinylate the BBB luminal plasma membrane surface proteins as previously described^31–33^, hereafter referred to as the *in vivo* classic surface biotinylation approach (**Fig. 2A**). Fluorescent co-staining confirmed successful, homogenous and specific biotinylation of the brain vasculature (**Fig. 2B**; **Fig. S1A**), and biochemical experiments validated the labeling and enrichment of the BEC-specific marker protein CD31, while pericyte and astrocyte markers PDGFRβ (platelet-derived growth factor receptor beta) and GFAP (glial fibrillary acidic protein) were absent (**Fig. S1B**). Despite the apparent labeling efficiency and cell type specificity of the method, only 494 surface proteins were detected by mass spectrometry following streptavidin column enrichment (**Supplementary Table 1**). Importantly, given the higher sensitivity of MS-based detection over Western Blot, we identified non-BEC proteins in the *in vivo* surface proteome (GFAP, EAA2 -excitatory amino acid transporter 2, GLNA -glutamine synthetase, NFL -neurofilament light chain), despite a lack of detection by Western Blot. To obtain a BEC-specific surface proteomic readout, we developed a filter to exclude non-BEC proteins. In detail, we used publicly available BEC-specific transcriptomes as a ground truth to remove detected protein identities that were not detected on RNA level, yielding 292 surface proteins (292/494 = 59% BEC specificity) (**Supplementary Table 1**). Frequency analysis of protein categories identified similar frequencies of signal transduction and cell-cell adhesion proteins compared to the in vitro dataset. A modest inflation in the transmembrane transporter category to >20% was noted to suggest that the *in vivo* approach is more selective towards this category of proteins present on the luminal plasma membrane surface (**Fig. 2C**). Nonetheless, the low recovery of surface proteins and considerable non-BEC contamination from this approach speak against further application for comprehensive profiling of the BEC surfaceome.

**Figure 2.**
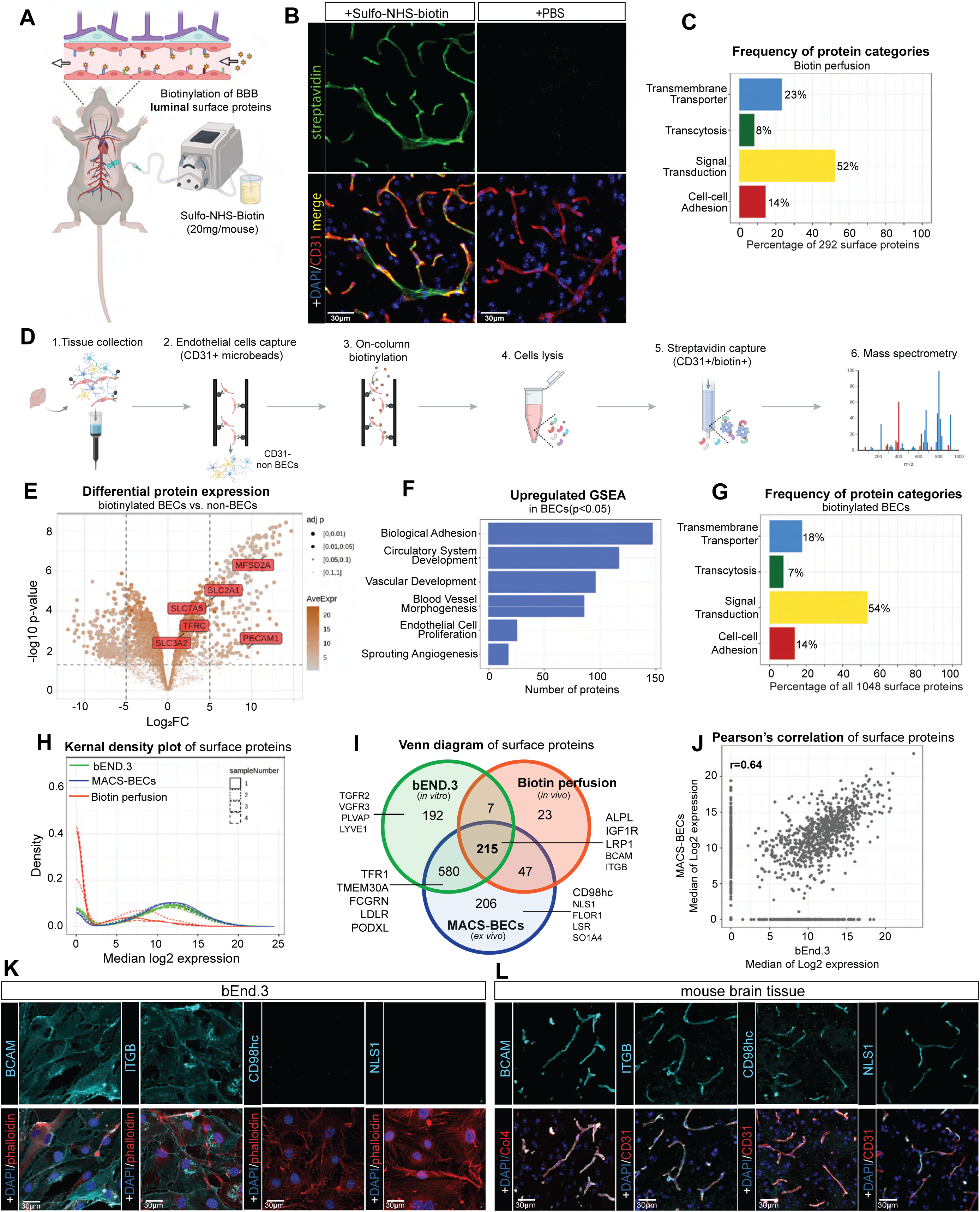
Biotin perfusion labeling and classic surface biotinylation of isolated brain endothelial cells. **(A)** Overview of transcardial perfusion in mice using Sulfo-NHS-SS-biotin to label BBB luminal surface proteins. n=3 independent biological replicates for mass spectrometry proteomic analysis. **(B)** Confocal image of PBS or Sulfo-NHS-SS-biotin perfused brain vasculature (n=3 independent biological replicates), where biotin labeling is visualised with streptavidin (green) and co-labeled with vessel marker CD31 (red) and nuclear stain DAPI (blue). Magnification 63x, scale bar 30μm. **(C)** Frequency analysis of surface protein functional categories of interest of all 292 surface proteins detected from biotin perfusion, percentages of signal transduction, cell-cell adhesion, transmembrane transport, and transcytosis-related proteins are shown. **(D)** Workflow of *ex vivo* surface biotinylation from magnetic-activated cell sorting (MACS) of mouse brain endothelial cells, on-column surface biotinylation of isolated BECs, and capture of biotinylated proteins for mass spectrometry analysis. n=3, pooled from 6 independent biological replicates for mass spectrometry proteomic analysis. **(E)** Volcano plot showing differentially expressed proteins from isolated BECs and non-BECs. Known BEC surface proteins are upregulated and annotated. **(F)** Gene set enrichment analysis (GSEA) showing significantly upregulated biological pathways in isolated BECs vs. non-BECs (p<0.05). P-values are calculated with Fisher’s exact test. **(G)** Frequency analysis of protein function categories of all 1048 surface proteins detected from ex vivo surface biotinylation of BECs, percentages of protein categories are shown. **(H)** Kernel density plot showing median Log2 expression distribution of surface proteins identified from bEnd.3 (*in vitro*), biotin perfusion (*in vivo*) and MACS-BECs (*ex vivo*) datasets. **(I)** Venn diagram displaying surface protein identity overlaps between the three datasets. Examples of shared or exclusive surface proteins are annotated. **(J)** Correlation analysis of median log2 expressions of surface proteins from bEnd.3 (*in vitro*) and MACS-BECs (*ex vivo*) datasets, non-zero Pearson’s correlation coefficient is shown. **(K-J)** Immunofluorescence validation of shared (BCAM, ITGB1) and exclusive (CD98hc, NLS1) surface proteins (cyan) in bEnd.3 cells and mouse brain vasculature, co-labeled with the cytostructural dye phalloidin (red) or vessel marker CD31 (red). Magnification 63x, scale bar 30μm.

### *Ex vivo* surface biotinylation of isolated BEC achieves superior surface proteome coverage and specificity

To improve the surface protein recovery and cell-type specificity, we implemented an *ex vivo* classic surface biotinylation approach, whereby mouse brain endothelial cells were firstly isolated using magnetic-assisted cell sorting (MACS) followed by on-column biotinylation with Sulfo-NHS-SS-biotin (**Fig. 2D**). Flow cytometry (**Fig. S1C**) and Western blot (**Fig. S1D**) confirmed the efficient isolation of BECs from the mouse whole brain using MACS; biotinylation of the MACS-purified BEC population was confirmed by streptavidin staining (**Fig. S1E**). Differential protein expression analysis of biotinylated BECs and biotinylated non-BECs (the MACS flowthrough fraction) after mass spectrometry further highlighted many significantly enriched surface proteins known as markers of BECs (**Fig. 2E**) (**Supplementary Table 1**), amongst which are the transferrin receptor (TFR1/*Tfrc*), CD98 heavy chain (CD98hc or 4F2/*Slc3a2*), CD98 light chain (LAT1/*Slc7a5*), solute carrier family 2, facilitated glucose transporter member 1 (GTR1 or GLUT1/*Slc2a1*), and sodium-dependent lysophosphatidylcholine symporter 1 (NLS1/*Mfsd2a*). Gene set enrichment analysis (GSEA) of the surface proteome revealed that the most significantly enriched pathways are predominantly centered on vascular development and functions (**Fig. 2F**) (**Supplementary Table 1**).

In contrast to the *in vivo* biotin perfusion, *ex vivo* surface biotinylation of isolated BECs yielded a substantially broader coverage of the surfaceome, with 1454 surface proteins detected by mass spectrometry following streptavidin column enrichment. The superior protein recovery could be attributed to more efficient labeling of both luminal and abluminal plasma membrane proteins from BECs in a single cell suspension and also upon removal of the glycocalyx. Of note, we observed slight astrocytic contamination in the purified BEC population (**Fig. S1D**). This was anticipated given the close proximity between brain endothelial cells and astrocytic endfeet in a functional neurovascular unit. Subsequently, the *ex vivo* surface proteome was filtered using the BEC-specific transcriptome as described above, yielding 1048 BEC-specific surface proteins (1048/1454 = 72% cell-type specificity) (**Supplementary Table 1**). Protein category frequency analysis revealed similar percentages of surface protein functions comparable to those of *in vitro* and *in vivo* methods described above (**Fig. 2G**).

We performed comparative analyses on the *in vitro*, *in vivo* and *ex vivo* surface proteome datasets of mouse brain endothelial cells after applying the scRNA transcriptomic filter. As demonstrated by the kernel density plot, we observed superior surface protein recovery from surface biotinylated bEnd.3 cells and freshly isolated BECs (**Fig. 2H**); the median abundance table of selected proteins also underscores the superiority of *ex vivo* surface biotinylation in recovering BEC surface proteins (**Fig. S1F**). The Venn diagram illustrates smaller overlaps between the *in vivo* and *in vitro* or *ex vivo* surface proteomes. Examples of surface proteins shared by all three datasets (ALPL -alkaline phosphatase, IGF1R -insulin-like growth factor 1 receptor, LRP1 -prolow-density lipoprotein receptor-related protein 1) (**Supplementary Table 1**), and more exclusive surface proteins (TFR1, CD98hc, TMEM30A -cell cycle control protein 30A, LDLR and PODXL), as current or potential brain delivery receptors have been annotated (**Fig. 2I**). The *in vitro* and *ex vivo* surface proteomes could be differentiated by additional exclusive hits (**Supplementary Table 1**); for example, bEnd.3 expresses unique signaling receptor subtypes *Tgfbr2*/TGFR2 and *Flt4*/VGFR3 and fenestrated endothelial markers PLVAP and LYVE1, whereas the isolated BEC proteome contains many specialised transporters and receptors such as NLS1/*Mfsd2a*, FOLR1/*Flor1*, LSR/*Lsr* and SO1A4*/Slco1a4*. Moreover, we detected a modest correlation of surface protein expression between the *in vitro* and *ex vivo* surface proteomes (**Fig. 2J**) with notable differential protein expressions (**Supplementary Table 1**), to hint at the limited translatability of bEnd.3 as an *in vitro* model to study BBB transport and brain delivery of therapeutics. Lastly, we selected BCAM and ITGB1 as shared surface proteins between all three methodologies, and CD98hc and NLS1/*Mfsd2a* as surface proteins exclusive to the *ex vivo* surface proteome for validation staining. In line with the proteomic result, we could only detect CD98hc and NLS1/*Mfsd2a* in the mouse brain vasculature and not *in vitro* (**Fig. 2K-L**). Taken together, this optimised *ex vivo* surface biotinylation workflow leads to robust and highly specific recovery of mouse BEC surface proteins and provides a valuable surfaceome resource to facilitate novel receptor identification.

### A novel AAV-mediated approach labels and captures BEC surface proteins *in situ*

While the classic biotinylation strategy described above provides a foundational map of the BEC surface proteome, the methodology is not compatible with protein recovery and identification from an intact neurovascular environment. As demonstrated, *ex vivo* surface biotinylation involves extracting BECs from their native neurovascular niche that may prelude temporal changes to the surfaceome composition^34^. To address this, we established a modular AAV-based system to drive BEC-specific surface expression of horseradish peroxidase (HRP) *in vivo*. This enables subsequent *in situ* proximity labeling on acute brain slices, where HRP catalyzes the oxidation of a biotin-tyramide (BxxP) substrate in the presence of hydrogen peroxide (H₂O₂) (**Fig. 3A**). Firstly, we designed a viral construct encoding a membrane-bound HRP with an HA-tag for visualisation, which was packaged into the novel BEC-tropic AAV-BI30^35^ or the established CNS-tropic AAV-PHP.eB capsid. To optimize expression and specificity, the HRP transgene was paired with either the ubiquitous CAG promoter or the endothelial-specific *Cdh5* (Cadherin-5) promoter (**Fig. 3A**).

**Figure 3.**
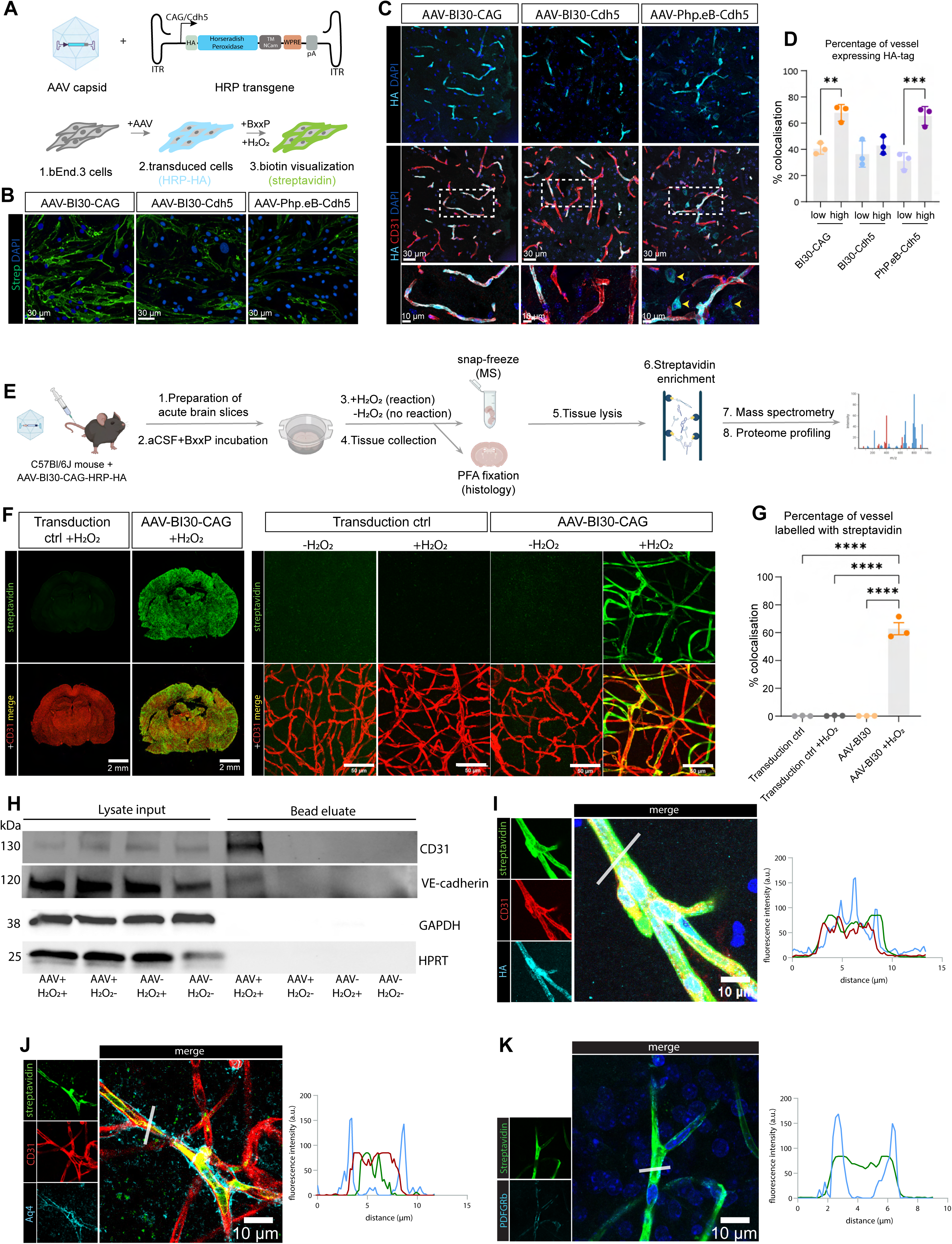
Establishment of in situ, AAV-mediated cell surface proximity labeling of mouse brain endothelial cells. **(A)** Upper panel: schematic of transgene constructs designed for cell surface labeling, containing a horseradish peroxide (HRP) fused to a transmembrane domain (TM) and an HA-tag, driven by either a ubiquitous (CAG) or endothelial-specific (Cdh5) promoter, before packaging into AAV-BI30 or AAV-PhP.eB. Lower panel: an overview of HRP-mediated cell surface labeling with biotin-tyramide (BxxP) and H_2_O_2_, followed by visualisation with streptavidin. **(B)** Representative confocal images of *in vitro* cell surface labeling in bEnd.3 cells expressing the indicated AAV constructs. Cells were treated with biotin-tyramide and H₂O₂ and stained for streptavidin (green) and DAPI (blue). Magnification 40x, scale bar 50μm. **(C)** Representative confocal images of AAV transduced brain vasculatures 4 weeks after tail-vein injection in C57Bl/6 mice. Sections are stained for the HA-tag (cyan), the endothelial marker CD31 (red), and DAPI (blue). Yellow arrowheads highlight transduction of non-BEC cell types in the PhP.eB-Cdh5 group. n=3 biological replicates per condition. Magnification 63x, scale bar 30μm. **(D)** Quantification of *in vivo* transduction efficiency at low (2x10^11^vg/animal) and high (1x10^12^vg/animal) viral titers, as percentage of CD31+ vessel expressing the HA-tag. Data points represent independent biological replicates (n=3). BI30-CAG, low: 40.57±2.46; BI30-CAG, high: 67.88±3.68; BI30-Cdh5, low: 36.49±9.99; BI30-Cdh5, high: 53.33±7.72; PhP.eB-Cdh5, low: 31.11±3.72; PhP.eB-Cdh5, high: 65.50±4.15. Welch’s t test, data expressed as mean ± SEM, ** p<0.01. **(E)** Schematic workflow of *in situ* cell surface labeling on acute brain slices from AAVBI30-transduced mice. **(F)** Left: representative whole slide images validating *in situ* cell surface labeling in 200 µm thick slices. Right: representative confocal images of enlarged ROIs. Streptavidin (green) and CD31 (red) stainings are shown for transduction ctrl and AAV-BI30-CAG slices, with and without the addition of H₂O₂. Magnification 63x, scale bar 50μm. **(G)** Quantification of *in situ* labeling efficiency across experimental conditions, as percentage of CD31+ vessel labelled with fluorescent streptavidin. Data points represent independent biological replicates (n=3). Kruskal-Wallis test followed by Dunn’s multiple comparison test, data expressed as mean ± SEM, **** p<0.0001 vs. AAV+H_2_O_2_+ group. **(H)** Western blot validation of streptavidin-bead enrichment after in situ cell surface labeling of BEC. Canonical endothelial surface markers (CD31, VE-cadherin) are only captured and enriched in the AAV+H₂O₂+ eluate but not eluates corresponding to other experimental conditions, while cytosolic proteins (GAPDH, HPRT) are absent. Lysate input: homogenised brain slice lysate; Bead eluate: homogenised brain slice lysate enriched and eluted from streptavidin bead. **(I–K)** High-resolution confocal images and quantitative line-profile analyses depicting the spatial distribution of fluorescence intensities. **(I)** Fluorescence profiles exhibit precise overlap between HA-tag (cyan), the streptavidin (green), and the endothelial marker CD31 (red). **(J)** Line-profile analysis confirms clear spatial segregation between the biotinylated endothelial surfaces and Aquaporin4 (Aq4)-positive astrocytic end-feet. **(K)** Line profiles showing modest overlap between streptavidin and the pericyte marker PDGFRβ.

*In vitro* validation confirmed that the AAV-BI30 constructs transduced both mouse (bEnd.3) and human (hCMEC/D3) brain endothelial cell lines as evidenced by HA-tag expression (**Fig. S2A**), with BI30-CAG-HRP leading to higher construct expression than BI30-*Cdh5*-HRP. Functional activity of the tethered HRP was verified through proximity labeling, where we observed a strong, membrane-localised streptavidin signal in BI30-CAG-HRP and to a lesser extent in BI30-*Cdh5*-HRP and PhP.eB-*Cdh5*-HRP, all in a dose-dependent manner in bEnd.3 and hCMEC/D3 (**Fig. 3B, Fig. S2A-B**). We next evaluated the efficiency and specificity of AAVs *in vivo* after tail-vein injection in C57Bl/6 wild-type mice. Quantitative colocalisation analysis between the transgene (HA-tag) and the vascular marker CD31 demonstrated a dose-dependent increase in transduction efficiency of brain endothelial cells, with a robust vascular coverage at high viral titre of 1x10^12^vg/animal (50-70% vessels expressing HA-tag) (**Fig. 3C-D**). Crucially, we observed distinct differences in cellular specificity. While the PHP.eB-*Cdh5*-HRP construct drove strong vascular expression, moderate-to-strong transduction of CNS parenchyma cells was observed despite the use of an endothelial-specific promoter. In contrast, BI30-CAG-HRP demonstrated superior specificity for the brain and spinal cord vasculatures 3 and 4 weeks post-injection (**Fig. 3C; Fig. S2C-D**). More importantly, the BI30-CAG-HRP construct led to high-level transgene expression in BEC with no detectable colocalisation in peripheral endothelial cells (**Fig. S2E**), validating the BEC tropism of the BI30 capsid. In view of its high vascular coverage and strict BEC specificity, BI30-CAG-HRP was selected for all subsequent *in situ* biotinylation experiments.

Using the optimised BI30-CAG-HRP platform, we implemented an *in situ* proximity labeling workflow in acute brain slices (**Fig. 3E**). Following a 4-week transduction period for peak HRP/HA-tag expression, slices were treated with BxxP and H₂O₂ to initiate the 1-minute labeling reaction. Reaction control (-H₂O₂) and transduction control (-BI30) showed negligible background, while reaction-positive (+H₂O₂, +BI30) slices exhibited a robust, vascular-like pattern of biotinylation (**Fig. 3F; Fig. S2F**). Quantitative analysis of high-resolution confocal images confirmed the precise colocalisation of biotinylated proteins (Streptavidin+) with the endothelial marker CD31, revealing a very high degree of colocalisation exclusively in the reaction positive (62.8%, p<0.0001) group, validating the lack of endogenous, unspecific labeling (**Fig. 3G-H)** and restricted labeling of brain endothelial cells within their neurovascular environment (**Fig. 3F)**. We performed biochemical validation on streptavidin-enriched eluates to demonstrate the specificity of the *in situ* labeling for surface proteins prior to proteomic analysis. Immunoblotting detected canonical endothelial surface markers CD31 and VE-cadherin exclusively in the biotinylated fraction, whereas cytosolic proteins such as glyceraldehyde-3-phosphate dehydrogenase (GAPDH) and hypoxanthine phosphoribosyltransferase (HPRT) were absent from the eluates (**Fig. 3H**).

We further interrogated the spatial fidelity of labeling within the tightly associated cells of the neurovascular unit using quantitative line-profile analysis. We observed precise overlapping fluorescence profiles for the HRP transgene (HA-tag), the biotinylation reporter (Streptavidin), and the endothelial marker CD31 (**Fig. 3I**). Further line profile analysis demonstrated clear spatial segregation between biotinylated cell surface and Aquaporin4 (Aqp4)-positive astrocytic end-feet (**Fig. 3J**). We detected a mild overlap between the streptavidin signal and the pericyte marker PDGFRβ. This observation is consistent with the close ultrastructural proximity of endothelial cells and pericytes, as the 10-15nm distance separating these cells^36^ falls within the established 20nm labeling radius of HRP radicals (**Fig. 3K**). Interestingly, we did not observe streptavidin signal in alpha-smooth muscle actin (⍺-SMA) covered arterioles indicating a lack of labeling of the brain arterioles/arteries (**Fig. S2G**). In summary, we have optimised and validated a novel AAV-BI30 mediated approach to label the mouse BEC surface with high selectivity and efficiency in their innate neurovascular environment.

### AAV-mediated BEC surface proteome profiling complements *ex vivo* surface biotinylation

For mass spectrometry measurements in our *in situ* surface proteomics approach, we paired up the Experimental sample (AAV, Reaction) with controls that lack either H_2_O_2_ (Reaction control: BI30-HRP+, H_2_O_2_-) or BI30-HRP (Transduction control: BI30-HRP-, H_2_O_2_+) in order to obtain surface protein identities specific to AAV-BI30 mediated cell surface labeling reaction (**Fig. 4A**). Differential expression analysis of the two pairs revealed many significantly upregulated brain endothelial cell surface proteins including expected hits such as CD31/*Pecam1*, TFR1/*Tfrc*, GLUT1*/Slc2a1*, LAT1/*Slc7a5* and CD98hc/*Slc3a2* (**Fig. 4B**). GSEA analysis further highlighted differentially upregulated biological pathways related to BEC function in the Experimental sample relative to both controls (**Fig. 4C**), supporting the feasibility of the AAV-mediated approach in cell surface labeling and capture *in situ*. We additionally correlated differential protein expressions between the Experimental sample and the two control samples, and the high correlation (r=0.872) of log2 fold-changes of BEC surface protein expressions between the two comparisons further validated our methodology (**Fig. 4D**).

**Figure 4.**
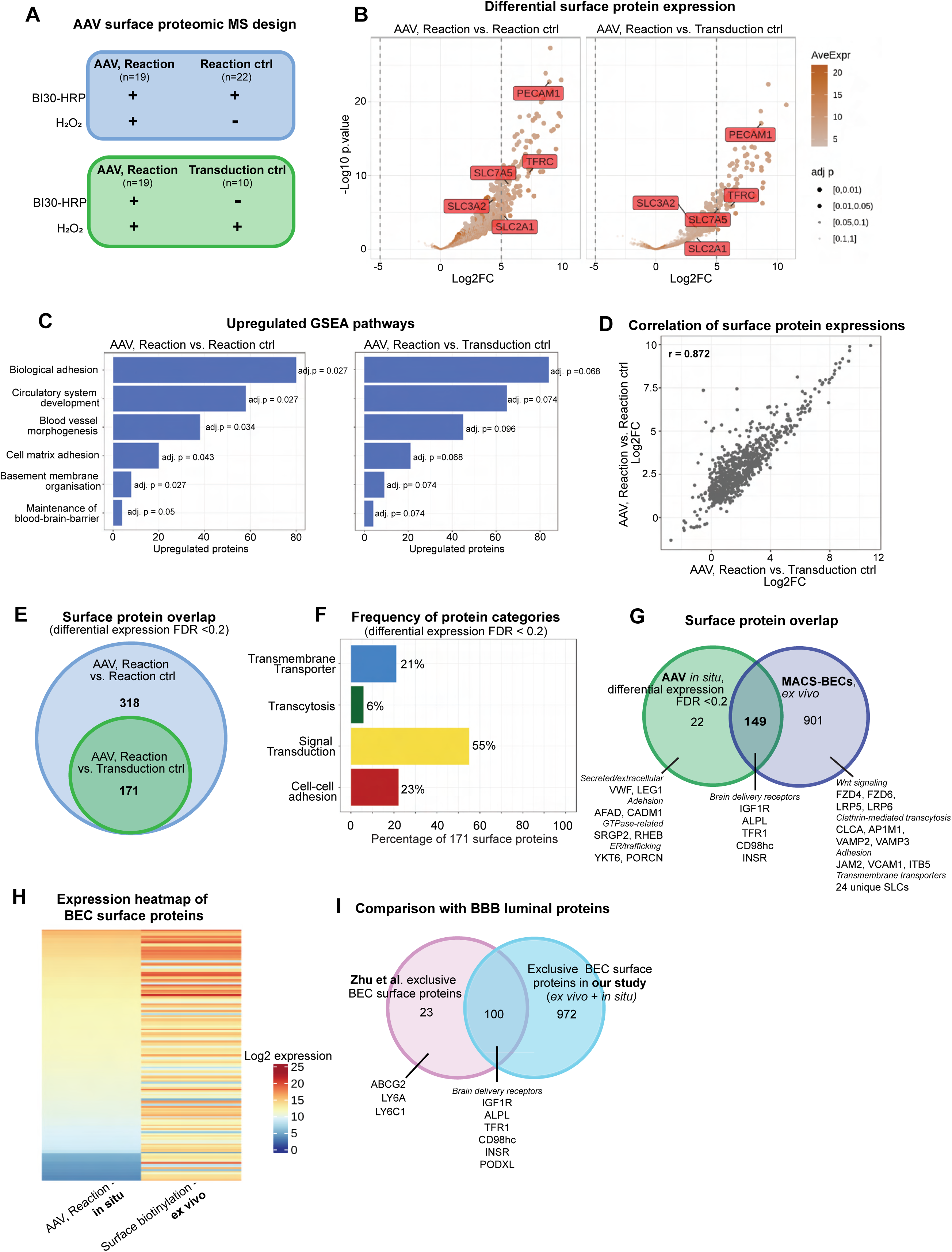
Surface proteomic analysis of mouse brain endothelial cells via AAV-mediated cell surface proximity labeling *in situ*. **(A)** Mass spectrometry study design of AAV-mediated cell surface labeling and surface proteomic, where AAV, reaction (n=19) is paired with Reaction ctrl (n=22) or Transduction ctrl (n=10). **(B)** Volcano plot showing differentially expressed surface proteins in the two MS pairs, examples of known BEC surface proteins are upregulated and annotated. **(C)** Gene set enrichment analysis (GSEA) showing upregulated biological pathways in AAV, Reaction group over either of the two controls. P-values are calculated with Fisher’s exact test. **(D)** Correlation analysis of surface protein expression log2 fold changes between AAV, Reaction vs. Transduction ctrl and AAV, Reaction vs. Reaction ctrl based on median expression levels. Pearson’s correlation coefficient is shown. **(E)** Venn diagram showing surface protein identity overlap between the two comparisons, including only surface proteins with a differential expression threshold of FDR <0.2. **(F)** Frequency analysis of protein function categories of 171 differentially expressed surface proteins from the two comparisons with a FDR<0.2, percentages of protein categories are shown. **(G)** Venn diagram showing protein identity overlap between differentially expressed surface proteins from AAV, *in situ* approach and surface proteins from the *ex vivo* surface biotinylation approach on MACS-isolated BECs. Examples of shared and exclusive surface proteins are listed and grouped by functions. **(H)** Heatmap of median log2 expression of the shared surface proteins from (G). **(I)** Venn diagram showing surface protein identity overlap between the combined BEC surface proteomes (*ex vivo* + *in situ*) and the luminal surface proteome reported by Zhu et al. Examples of shared and exclusive surface proteins are annotated.

To shortlist significantly enriched surface proteins and achieve better signal-to-noise ratio, we applied a differential expression significance cutoff of FDR<0.2. This analysis yielded 781 surface proteins in the Experimental sample vs. Reaction control, and 247 surface proteins in the Experimental sample vs. Transduction control comparison. The shortlisted surface proteins from each comparison were filtered with the BEC scRNA data as previously described, which retained 489 BEC surface proteins in Experimental sample vs. Reaction control, and 171 BEC surface proteins in the Experimental sample vs. Transduction control comparison (**Fig. 4E**; 489/781 = 63% BEC specificity, 171/247 = 69% BEC specificity) (**Supplementary Table 1**). Importantly, all proteins identified from the Experimental sample vs. Transduction control constituted a protein subset of the Experimental sample vs. Reaction control pair and showed complete overlap (**Fig. 4E**). A protein category frequency analysis on the overlapped 171 BEC surface proteins from the two AAV comparisons revealed similar protein category frequencies as those from the *ex vivo* classic surface biotinylation approach (**Fig. 4F**).

Protein overlap analysis identified 149 shared BEC-specific surface proteins between the *ex vivo* surface biotinylation and *in situ* AAV surface proteomic datasets, including known brain delivery receptors such as IGF1R, TFR1 and CD98hc (**Fig. 4G**) (**Supplementary Table 1**). Moreover, we demonstrated that the shared surface proteins from the two approaches show comparable abundance (**Fig. 4H**). Exclusive surface proteins detected in the differentially expressed AAV surface proteome include secreted proteins (VWF, LEG1) and unique adhesion molecules (AFAD, CADM1), and the exclusive surface proteome of *ex vivo* surface biotinylated BECs encompasses Wnt signaling receptors/co-receptors, clathrin-mediated transcytosis proteins and 24 exclusive solute carrier proteins/transporters (SLCs). Thus, although the *ex vivo* surface biotinylation approach led to superior surface proteome recovery, the exclusivity of detected surface proteins highlights the complementarity of the two methodologies, which when combined cover 1072 BEC surface proteins (**Fig. 4G**).

Lastly, we compared the combined BEC surface proteome of 1072 proteins with the BBB luminal proteome recovered from a perfusion-based, lectin-conjugated peroxidase approach, which entails the same proximity labeling chemistry (BxxP + H_2_O_2_) to tag and extract mouse BBB luminal proteins^37^. Re-analysis of the reported 390 BBB luminal proteins using our surface filter identified 174 of those (45%) as cell surface proteins, and 123 of which (71%) were further confirmed as BEC-specific proteins after applying the BEC scRNA filter (**Supplementary Table 1**). Critically, we demonstrated that the two lists overlap significantly: ∼80% of the BBB luminal proteins (100/123) are shared by the combined BEC surface proteome and include many brain delivery receptors (**Fig. 4I**), while the exclusive surface identities disclosed in the luminal proteome (23/123) further enrich the 1072 surface proteome uncovered in this study.

### Comparative surface proteomic analysis between brain and peripheral endothelial cells identifies two receptor candidates for brain delivery

To understand the unique features of the BEC surfaceome and facilitate the identification of receptors that are more selective towards the BBB, we compared the brain with the peripheral endothelial surface proteomes. Given the depth of surface proteome recovery from the *ex vivo* classic surface biotinylation approach, such a method was applied to capture and profile the surface proteomes of mouse peripheral endothelial cells. We selected the lungs and liver as representative peripheral tissues, given that the lung and liver endothelial cells display increased permeability and structurally cover the extremes of vascular heterogeneity with continuous (lung, similar to brain) and discontinuous/sinusoidal (liver, very different to brain) endothelium. Peripheral endothelial cells were isolated using MACS and surface biotinylated as previously described for brain endothelial cells (**Fig. 5A**). Flow cytometry analysis confirmed the successful isolation and biotinylation of CD31+ endothelial cells from the lungs and liver (**Fig. S3A-B**).

**Figure 5.**
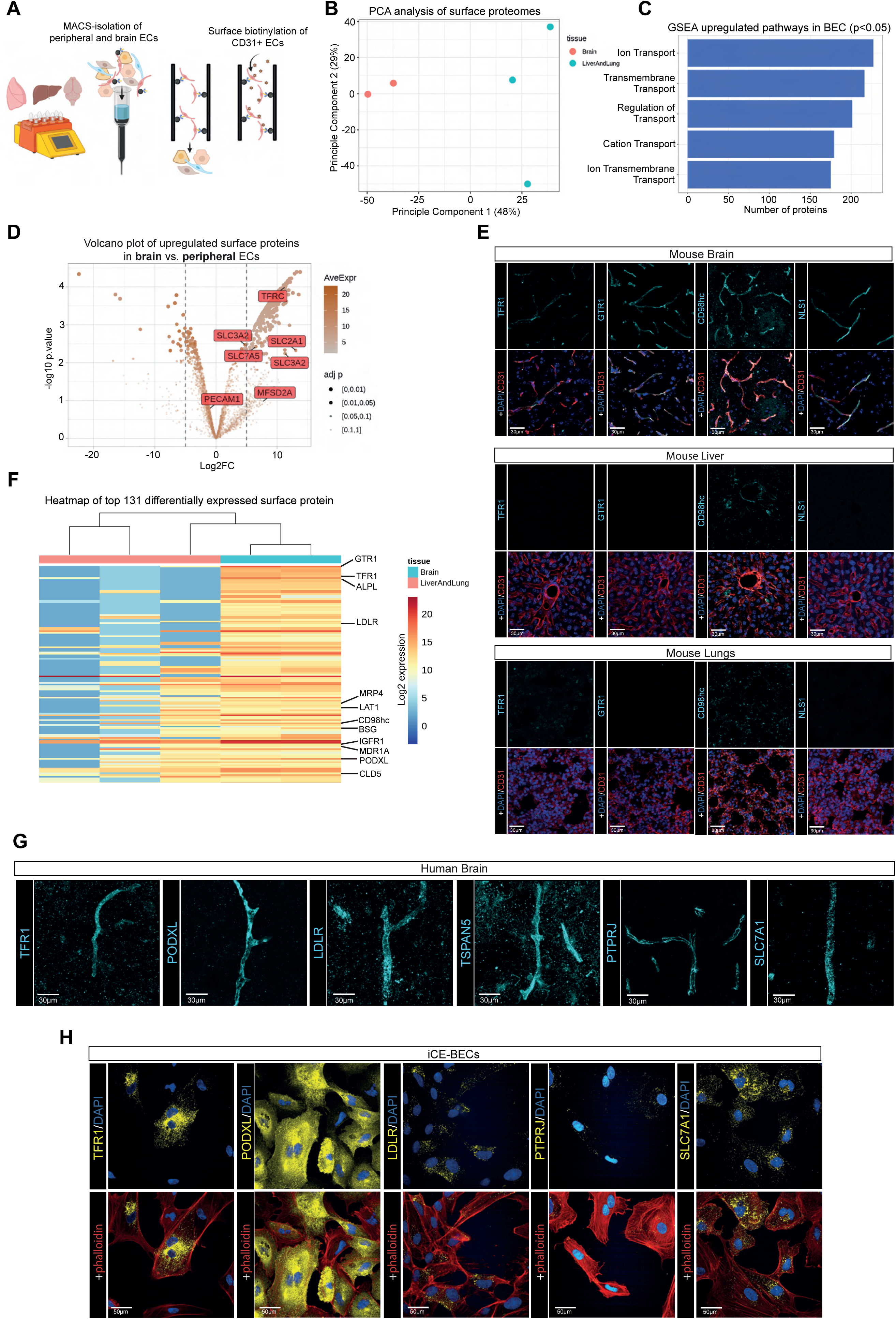
Comparison of brain and peripheral endothelial cell surface proteomes. **(A)** Overview of *ex vivo* surface biotinylation of brain and peripheral endothelial cells, including magnetic-activated cell sorting of endothelial cells from brain, liver and the lungs and on-column biotinylation of the isolated ECs. For mass spectrometry proteomic analysis, BEC n=2, pooled from 6 independent biological replicates, and PEC n=3, pooled from 9 independent biological replicates. **(B)** Principal component analysis (PCA) of the surface proteomes extracted from brain and peripheral ECs. **(C)** Gene set enrichment analysis (GSEA) showing significantly upregulated biological pathways in brain vs. peripheral ECs (p<0.05). P-values are calculated with Fisher’s exact test **(D)** Volcano plot showing differentially expressed surface proteins in brain vs. peripheral ECs, many known BEC transporters and receptors are upregulated and annotated. **(E)** Immunofluorescence validation staining of TFR1/*Tfrc*, GLUT1/*Slc2a1*, CD98hc/*Slc3a2* and NLS1/*Mfsd2a* (cyan) in brain, liver and lung tissues, co-labelled with CD31 as vessel marker (red) and nuclear stain DAPI. Magnification 63x, scale bar 30μm. **(F)** Heatmap of 131 differentially expressed surface proteins in brain EC over peripheral ECs. Examples of BEC-enriched surface proteins are annotated. **(G)** Representative confocal images of the selected, brain-enriched surface proteins (cyan) from human brain sections: TFR1*/TFRC*, PODXL/*PODXL*, LDLR/*LDLR*, PTPRJ*/PTPRJ*, CAT1/*SLC7A1* and TSN5/*TSPAN5*. Magnification 40x, scale bar 30μm. **(H)** Representative confocal images of human iCE-BECs following incubation with antibodies targeting TFR1*/TFRC*, PODXL/*PODXL*, LDLR/*LDLR*, PTPRJ*/PTPRJ* and CAT1/*SLC7A1* at a concentration of 10μg/ml for 120 minutes. Intracellular signals of internalised antibodies (yellow) are visualised with fluorescent antibodies in fixed cells; nuclei and cytoskeleton are stained with DAPI (blue) and phalloidin (red). Magnification 63x, scale bar 50μm.

Surface proteomic readouts of the lungs and liver were combined to represent a single peripheral endothelial cell (PEC) compartment. Principal component analysis (PCA) revealed significant differences in the brain and peripheral surface proteomic composition in the first principal component (48%) (**Fig. 5B**). GSEA highlighted biological pathways that are specifically and significantly upregulated in the BEC surface proteome over the PEC surface proteomes (**Fig. 5C**) (**Supplementary Table 1**), mostly encompassing ion transport, cation transport and transmembrane transport pathways. This finding supports the unique specialisation of BECs in transmembrane transport compared to their peripheral counterparts. Differential expression analysis of the recovered surface proteomes identified 247 (Log2FC>1.5, p<0.05) significantly upregulated surface proteins in BECs compared to PECs (**Fig. 5D**), including GLUT1/*Slc2a1* (log2FC=13.0, pFDR=0.005), *Tfrc*/TFR1 (log2FC=11.3, p <0.001), CD98hc/*Slc3a2* (isoform I: log2FC=4.8, p=0.003; isoform II: log2FC = 11.3, p=0.006) and *Slc7a5*/LAT1 (log2FC=6.5, p=0.004); applying the BEC scRNA filter yielded 131 (Log2FC<1.5, p<0.05) differentially expressed BEC specific surface proteins (**Supplementary Table 1**). Immunofluorescence staining of the selected markers TFR1, GTR1, CD98hc and NLS1 validated their differentially increased expression in the mouse brain vasculature (**Fig. 5E**). The heatmap displays the relative abundance of the 131 differentially upregulated surface proteins in BEC ranked by Log2 fold change (**Fig. 5F**). Transferrin receptor (TFR1/*Tfrc*) represents one of the most differentially upregulated surface proteins in such brain-to-periphery analysis, along with GTR1/*Slc2a1*, ALPL/*Alpl* and LDLR/*Ldlr*. The list is followed by ATP-binding cassette subfamily C member 4 (MRP4/*Abcc4*), LAT1/*Slc7a5*, CD98hc/*Slc3a2*, basigin (BSG/*Bsg*), IGF1R/*Igf1r*, ATP-Binding Cassette Sub-Family B Member 1/p-glycoprotein (MDR1A/*Abcb1a*), podocalyxin-like protein 1 PODXL/*Podxl* and claudin-5 (CLD5/*Cldn5*), which show intermediate to modest differential expressions between BEC and PEC. Our comparative surface proteomic analysis highlights enriched surface proteins that are actively pursued as shuttle targets for brain delivery^14–18,38,39^, such that our orthogonal approach further confirms the brain selectivity of known BEC targets. More importantly, we uncovered many more previously uncharacterised or understudied BEC surface proteins, and additional functional studies are warranted to determine their suitability as the next-generation brain delivery targets.

To demonstrate the capability of our approach to identify meaningful receptor candidates for brain delivery, we selected six (TFR1/*TFRC*, PODXL/*PODXL*, LDLR/*LDLR*, PTPRJ*/PTPRJ*, CAT1/*SLC7A1,* TSN5/*TSPAN5*) of the previously identified brain-enriched surface proteins based on high protein abundance and the availability of commercial antibodies against the extracellular domain of the human homolog of the surface proteins. To ensure translational validity of our findings, we confirmed expression of all six receptors by immunohistochemistry on human brain sections and demonstrated expression of all six receptors in the vasculature (**Fig. 5G**). In the next step, we investigated whether these receptors have the capability of internalizing which is a pre-requisite for crossing the blood brain barrier. Treatment of iCE-BEC cells with antibodies against the six targets revealed that antibodies against four (LDLR, PTPRJ, PODXL and CAT1) undergo internalization similar to the well-established Brainshuttle targeting TfR (**Fig. 5H**). This data shows that the four receptors meet two requirements for brain delivery target receptors: 1) abundant and enriched expression on the human brain vasculature and 2) the capacity to internalize with a cargo. PODXL emerged as the most promising internalising receptor in view of the extensive antibody internalisation far exceeding that of the TfR benchmark. Therefore, we focused our following analyses on PODXL as a viable target receptor for delivering therapeutic payloads across the BBB.

### In vitro transcytosis assays demonstrate potential of Podocalyxin as brain delivery target

Endocytosis alone does not guarantee productive transcellular delivery across the BBB^40–42^. Internalized antibodies frequently undergo apical recycling or lysosomal clearance rather than functional abluminal exocytosis. To determine whether PODXL engagement mediates effective transcytosis, we quantified the transcytosis capability and kinetics a of a novel podocalyxin-targeting antibody (PODXL-mAb), designed in-house as described in detail in the Methods section, in comparison to an established TfR Brainshuttle (TfR-BrS) construct. The novel PODXL-mAb demonstrated high-capacity transcytosis, substantially outperforming the low-affinity TfR-BrS (**Fig. 6B**). The absolute transcytosis for the PODXL-mAb reached 16,742 pg at 48 h and 13,709 pg at 72 h, representing a >50-fold increase over the maximum transport capacity of the benchmark TfR-BrS (320 pg at 72 h) (**Fig. 6B**). The quantitative distribution of the TfR or PODXL targeting antibodies towards the apical (recycling), basolateral (transcytosis) and intracellular compartments established distinct trafficking kinetics between the targets across a 72h time course (**Fig. 6C**). The TfR-BrS initiated rapid transport out of the cell with 17.9% transcytosis and 47.7% recycling after 1h of chasing. In contrast, the PODXL-mAb exhibited an initial lag phase with 1.9% transcytosis and 14.7% recycling at 1 h (**Fig. 6C**). At intermediate time points, the relative compartmental proportions of the TfR-BrS and PODXL-mAb converged despite their initial kinetic offset: transcytosis accounted for 13.9% (TfR-BrS) versus 9.9% (PODXL-mAb) at 5h, and 24.4% (TfR-BrS) versus 23.1% (PODXL-mAb) at 24h (**Fig. 6C**). However, divergent sorting pathways re-emerged late in the trafficking timeline. Between 1h and 72h, the recycled fraction of the TfR-BrS stabilized between 42.7% and 55.9%, while its transcytosed fraction grew steadily from 17.9% to 37.3%. For the PODXL-mAb, relative transcytosis surged to 62.0 % at 72 h. Consequently, despite the initial lag of transcytosis, the relative and absolute transcytosis of the PODXL-mAb was superior in comparison to the benchmark TfR-BrS *in vitro* (**Fig. 6 B, C**). We next examined the *in vitro* internalization of a PODXL-mAb, and we demonstrated that the PODXL-mAb exhibited rapid, robust, and sustained cellular internalization relative to classic TfR-mAbs in human brain endothelial cells (hCMEC/D3) (**Fig. 6D, E**).

**Figure 6.**
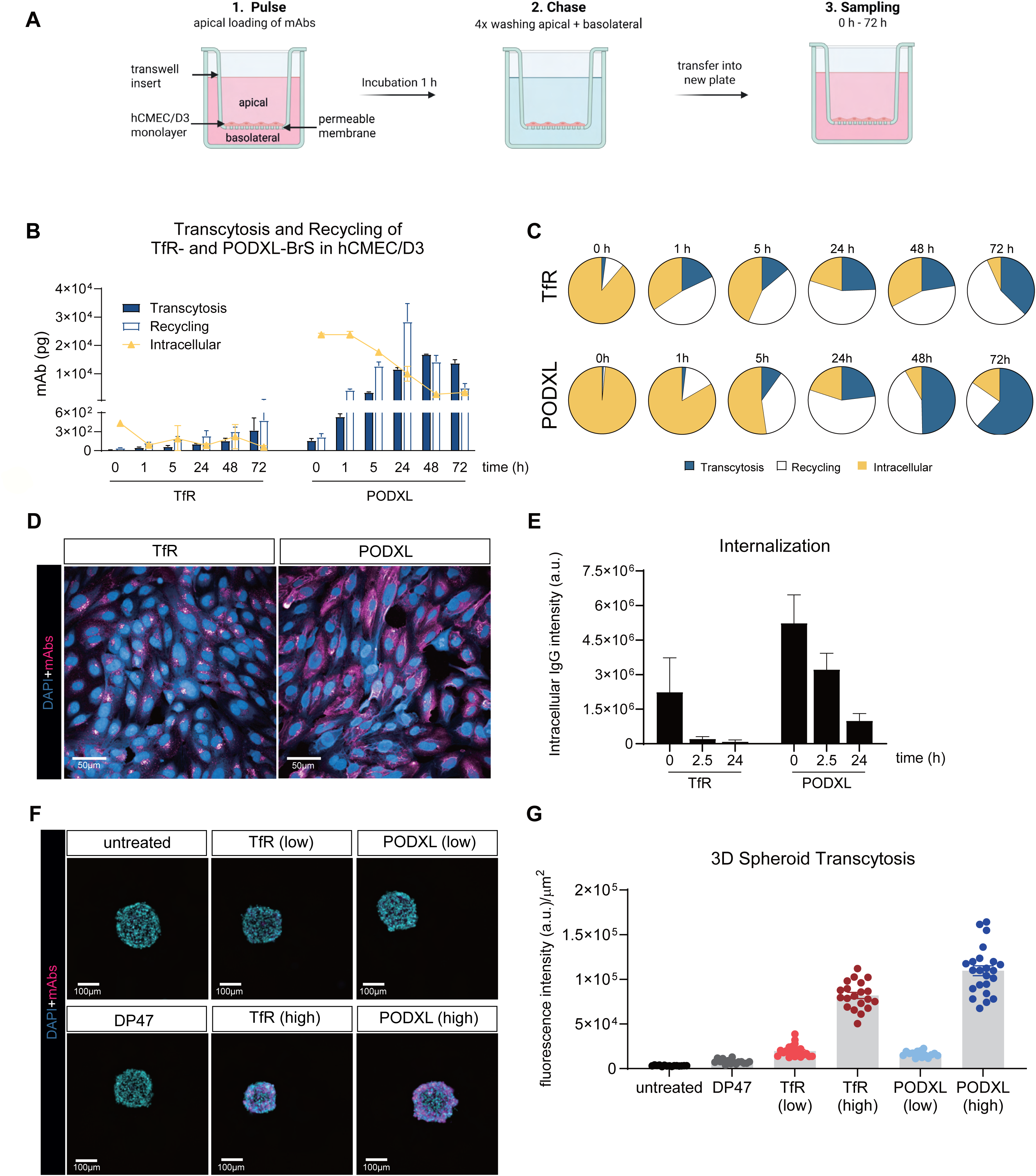
2D transwell transcytosis, internalization and *3D spheroid transcytosis of* PODXL-targeting antibodies. **(A)** Schematic of the experimental workflow for in vitro 2D transwell transcytosis assay. Confluent brain endothelial cells are cultured in transwells, incubated with TfR or PODXL brainshuttle variants, followed by extensive washing and chasing for 0-72 h. Samples are collected from cell lysates, apical and basolateral chambers to depict recycling and transcytosis, respectively. **(B-C)** Time-dependent amount (B) or percentual distribution (C) of intracellular (yellow), transcytosed (blue) and recycled (white) PODXL or TfR Brainshuttles determined via human IgG ELISA. **(D)** Representative confocal images of human hCMEC/D3 following incubation with 30 nM TfR or PODXL Brainshuttle variants for 30 min. Intracellular Brainshuttles are visualised by ICC (magenta); nuclei and cell membranes are stained with DAPI and CellMask (blue). Magnification 40x, scale bar 50μm. **(E)** Quantification of intracellular Brainshuttle fluorescence intensity over time. **(F)** Representative immunofluorescence images showing transcytosis of monoclonal antibodies into the core of human BBB spheroids (magenta), following incubation with the Brainshuttle constructs for 4 hours at 100 nM. Magnification X20, scale bar 100μm. **(G)** Quantification of 3D spheroid transcytosis as fluorescence intensity per μm^2^. Values represent individual spheroids (dots) and median of a minimum of 15 spheroids per condition (n≥15).

To evaluate these findings in an alternative BBB model, we performed a 3D spheroid transcytosis assay (**Fig. 6F**). This assay setup mimics the three-dimensional organization of the BBB^43^, comprising an astrocyte core enveloped by endothelial cells supported by pericytes. Transcytosis was determined by image-based detection and quantification of TfR and PODXL antibodies within the spheroid core. Consistent with our transwell observations, PODXL-mAb exhibited elevated transcytosis relative to TfR-BrS (**Fig.6F, G**), confirming that endothelial cell polarization and trafficking processes are functionally comparable across both *in vitro* models including the more complex 3D spheroid model.

While future studies are needed to further elucidate the transcytosis route of PODXL and evaluate the capacity of PODXL-targeting Brainshuttles to transport therapeutic cargos across the BBB *in vivo*, these findings demonstrate that while classical TfR-mediated transcytosis operates with rapid initial kinetics limited by saturation ceilings, PODXL engagement accesses a distinct, high-capacity pathway capable of delivering substantially higher absolute mAb quantities across brain endothelial barriers. Functional validation of PODXL confirms that surface proteomic profiling effectively uncovers non-canonical BBB targets with superior transcellular transport parameters compared to established Brainshuttles in BECs.

## Discussion

The development of highly specific, next-generation Brainshuttles has long been hindered by our incomplete understanding of the brain endothelial cell (BEC) surfaceome. In this study, we overcame current profiling limitations and generated a carefully cross-validated map of the neurovascular surface, providing a reliable source for identifying novel receptor targets for CNS drug delivery and deepening our understanding of the blood brain barrier makeup .

While advancing genomic technologies have significantly enriched our understanding of the transcriptional and epigenetic composition of BECs in health and disease^20,44^, the field accepts the need to profile BECs on the protein level, as transcript-to-protein correlation is only limited to moderate^45,46^ and proteomic analysis provides a more quantitative assessment of target abundance. Proteomic efforts in neurovascular biology to date encompass *in vitro* BBB models^23,30^, isolated microvessels/BECs^14,21,22^ and *in vivo* perfusion labeling^31,32,36,45^, with an increasing interest to specifically profile the surface proteome of BECs to accelerate brain delivery receptor identification and improve understanding of BBB biology in development and disease^46^. As current proteomic methodologies often struggle with profiling depth or specificity, we have applied a variety of different labeling approaches and combined them with state-of-the-art analytical workstreams. Specifically, we have devised a hierarchical clustering method to identify surface proteins based on the clustered cellular component GO terms. Such a method allows us to systematically interrogate all MS-detected proteins across different experimental setups and filter out potential contaminations from intracellular proteins. In addition, we have employed a scRNA filter to remove any non-BEC proteins that may contaminate our dataset, thus using transcriptomic data to establish a ground truth of gene expression in BECs. The impact of applying this additional filter is exemplified in our *ex vivo* approach where applying the BEC scRNA filter reveals a cell-type specificity of 72% (1048 BEC, surface proteins), however it should be noted that because low abundance transcripts could also be underrepresented in a particular scRNA database (e.g. *Mfsd2a*, *Lrp1*), the encoded proteins are subsequently filtered out as false negatives.

Previous studies have observed a substantial transcriptomic change in BECs when cultured *in vitro* compared to BECs in their physiological environment^48,49^, which also predicts discrepancy in their protein compositions. Crucially, *in vitro* culture led to a rapid loss of BEC/BBB signature genes including solute carrier proteins (SLC) family, ATP-binding cassette (ABC) transporters, tight junction gene *Ocln* (occludin) and the lipid transporter *Mfsd2a*^48^. Proteomic analysis also validated differential expressions in transporter and tight junction proteins in the in *vitro* BBB model versus isolated microvessels, including decreased expression of *Slc3a2*, *Slc7a5*, *Cldn5* and *Mfsd2a*^22^. Our findings echoed these previous studies^22,48^, as our data shows that only the surface proteome of *ex vivo* surface biotinylated mouse BECs, but not that of bEnd.3 cells, contained BEC characteristic hits such as CD98hc/*Slc3a2* and NLS1*/Mfsd2a*, and an overall downregulation of BEC signature surface proteins in bEnd.3 cells was noted (**Fig.S1F**). While our novel *in situ* approach to profile the surface proteome of BECs in their local environment succeeded in specifically identifying proteins absent in the *ex vivo* dataset, including exclusive secreted proteins (VWF/*Vwf*, LEG1/*Lgals1*), adhesion molecules (AFDN/*Afdn*, CADM1/*Cadm1*) and solute carrier proteins (CTL2/*Slc44a2*, S12A6/*Slc12a6*), the overall depth of protein recovery was lower compared to the *ex vivo* approach. Ultimately, we combined the distinct strengths of these datasets by integrating the *in situ* surfaceome as a necessary complement to the *ex vivo* results, allowing us to compile a comprehensive list of BEC surface targets.

Previous cross-species comparisons revealed considerable differences in the BBB proteomic makeups between rodents and primates^21,22^, including differential expressions of solute carrier (SLC) and ATP-binding cassette transporter (ABC) protein families^22^. Our *in vitro* surface biotinylation analysis also reported only modest correlations in the surface protein expressions between mouse and human BECs. Additionally, it pointed out the presence of differentially expressed proteins in the two examined human models (e.g. iCE-BEC exclusive: IGF1R/*Igf1r*, LRP1/*lrp1*; hCMEC/D3 exclusive: GTR10/*Slc2a10*, B3A2/*Slc4a2*), emphasizing the importance of careful human model selection when studying specific receptors and transporters *in vitro.* Moreover, discrepancies between the *in vitro* and *ex vivo* surfaceome compositions highlight the need for *ex vivo* validation of surface protein expression to ensure the translatability of identified receptors (e.g. markers of peripheral endothelial cells exclusively detected *in vitro*: PLVAP/*Plvap*, LYVE1/*Lyve1*; markers specific to brain endothelial cells exclusively detected *ex vivo*: NLS1/*Mfsd2a*, CD98hc/*Slc3a2*). As our optimised *ex vivo* surface biotinylation methodology offers superior surface protein recovery while maintaining a more physiologically relevant BEC signature, moving forward, we envision to apply this approach to profile the surface proteomes of isolated NHP and human BECs to facilitate species-specific identification of novel brain delivery targets.

A major challenge in CNS drug delivery is off-target accumulation in the periphery^11–13^, highlighting the need for receptors specifically enriched on the brain vasculature. Leveraging the superior depth and specificity of our *ex vivo* screening platform, we directly compared BECs against peripheral endothelial cells. The value of our methodological advancements become immediately evident when benchmarked against previous profiling efforts. Compared to the whole-cell proteomic analysis by Yu et al.^45^, which yielded 23 differentially expressed surface proteins between BECs and peripheral ECs, our *ex vivo* approach identified 131 BEC-enriched surface proteins, including 9 out of the 10 known transporters/receptors described by Yu et al. (FDR<0.05 in our dataset: *Slc2a1, Slco1c1, Bsg, Tfrc*; FDR >0.05 in our dataset: *Slc30a1, Slc16a1, Abcg2, Abcb1a, Igf1r*), highlighting the efficiency and depth of our methodology in uncovering known and unknown BEC-specific surface proteins.

The value of our BEC surface proteomics dataset is highlighted by the identification of previously undercharacterized targets with high translational potential. For all selected targets we validated vascular expression in IHC on human brain sections which demonstrates the quality of our dataset and shows translatability of our results. More importantly, we demonstrated functional internalization of four selected receptor candidates *in vitro* to various extents, which is likely rooted in the biology of the targets or could be attributable to the properties of the tested antibodies. Amongst the receptors, CAT1/*Slc7a1* was identified as a critical regulator of the developing BBB in a recent luminal surface proteomic screen^37^ and a BEC-enriched surface receptor capable of internalisation and transcytosis^50^, whereas LDLR has already been explored elsewhere as a receptor for brain delivery via peptide vector or lipid nanoparticles^51,52^. PODXL emerged as the best performing candidate in the internalization assay. While Ito *et al.*^53^ initially reported PODXL as an abundant brain endothelial cell surface protein capable of endocytosis, a recent super-resolution microscopy study pinpointed its surface localisation to the luminal side of the mouse brain endothelium^54^. We confirmed its high enrichment on the native neurovascular surface via a cross-validated proteomic approach, and additionally uncovered that PODXL exhibits superior transcytosis kinetics and internalisation profiles that are fundamentally distinct from those of the canonical TfR pathway in 2D and multicellular spheroid BBB model. The precise endocytic route and intracellular trafficking mechanism of PODXL remain to be fully defined. Whether the enhanced cellular retention serves as a productive intracellular reservoir feeding late-phase transcytosis or represents transient entrapment that could limit overall brain bioavailability also requires further functional clarification. While our *in vitro* internalization data positions PODXL as a suitable next generation Brainshuttle receptor, confirmatory *in vivo* brain uptake studies will be necessary to determine whether PODXL represents a viable alternative to established BBB delivery platforms. Further investigation is also needed to gauge the optimization potential for PODXL binders for brain delivery including tailoring of epitope, affinity, and valency, which have all been shown to be critical determinants of functional TfR-based Brainshuttles^55–57^.

Overall, our extensive mapping of the BEC surfaceome across model systems together with the optimization of advanced methodological and analytical tools, provide a unique resource to accelerate discovery of next-generation brain delivery receptors with functional potentials.

## Materials and Methods

### Mice

All animal procedures were performed in strict adherence to the Swiss federal regulations on animal protection and approved by the appropriate governmental authorities, to the rules of the AAALAC and with the explicit approval of the local veterinary authority (permission number 1902). Mice were acclimated to the test facility for at least 1 week before starting experiments. Mice were housed in groups of 3 per cage (GM500, Tecniplast), unless instances of aggression between littermates required single housing. Woodchip bedding (SAFE FS 14, J. Rettenmaier & Söhne GmbH) was used in cages, with nesting material and additional in-cage enrichment items provided, which were replaced during each cage change. Mice had access to prefiltered sterile water and standard mouse chow (Kliba Nafag 3439) ad libitum. Temperature (22°C±2°C) and humidity (50±10%) were controlled in housing and experimental rooms, and mice were maintained under a 12h:12h Light:Dark cycle. The experimental cohorts consisted of C57BL/6 wild-type mice (Charles River Laboratories) aged between 8-12 weeks. Both male and female animals were used across all experiments unless explicitly noted. For viral transduction, mice received tail injections of a max volume of 100µL of viral particles in saline solution at either 2x10^11vg/animal or 1x10^12vg/animal. Transduction control mice received 100uL of saline. After three or four weeks of transduction, mice were anesthetized with pentobarbital.

### Cell culture

#### 2D cell culture models

Mouse brain endothelial cells (bEnd.3) were maintained in DMEM supplemented with 10% FBS and 1% penicillin/streptomycin and cultured at 37°C in a humidified incubator with an atmosphere of 95% air and 5% CO_2_. Human Cerebral Microvascular Endothelial Cells (hCMEC/D3) were maintained in EndoGrowth Medium supplemented with FBS, hydrocortisone, hFGF-B, VEGF, R3-IGF-1, ascorbic acid, hEGF and heparin (EGM-2, Lonza). Both cell lines were regularly passaged in T75 flasks every 3-4 days or when reaching a confluency of 85-90% for a maximum of 20 passages for bEnd.3 cells and 12 passages for hCMEC/D3 cells to prevent phenotypic drift. Human induced pluripotent stem cells (hiPSCs) were differentiated into inducible differentiation via chemical cocktail and extracellular matrix support for brain endothelial cells (iCE-BECs) as described in detail previously^58^. At day 11, PECAM1-positive cells were isolated by MACS and matured in media supplemented with CHIR-99021, SB-431542, and cAMP on vitronectin/fibronectin-coated plates until day 14.

### 3D blood-brain barrier spheroids model

Antibody-mediated transcytosis was evaluated using a 3D BBB model previously described^43,59^. In brief, high-throughput blood–brain barrier (BBB) spheroids were generated using polyethylene glycol (PEG) hydrogel arrays featuring microcavities (600 µm diameter, 720 µm depth) in a 96-well format (GRI3D®, SunBioscience).

### 2D Cell Culture for BBB Spheroids

Primary human astrocytes (HA; ScienCell Research Laboratories) were expanded in Astrocyte Growth Medium (AGM: Astrocyte Medium supplemented with 2% FBS, 1% Astrocytes Growth Supplement, and1% penicillin/streptomycin). Human brain microvascular pericytes (HBVP; ScienCell) were cultured in Pericyte Growth Medium (PGM: Pericyte Medium containing 2% FBS, 1% Pericyte Growth Supplement, and 1% penicillin/streptomycin). Poly-L-lysine-coated (μg/cm2) T-75 flasks were used for maintaining HA and HBVP cultures. Human cerebral microvascular endothelial cells (hCMEC/D3; Merck) were grown in Endothelial Basal Medium-2 (EBM-2; Lonza) enriched with EGM-2 SingleQuots supplements (hydrocortisone, GA-1000, 2% FBS, hEGF, VEGF, hFGF-B, R3-IGF-1, ascorbic acid, and heparin).

Cultures were maintained at 37°C in a humidified 5% CO_2_ atmosphere, with routine media replenishment every two days. Cells were harvested at 90% confluence for experimental seeding. HA and HBVP were utilized between passages 1 and 4, whereas hCMEC/D3 cells were used up to passage 10. BBB spheroid assembly was performed in VEGF-deficient EGM-2 medium, designated as Spheroid Medium (SM).

### Generation of Multicellular BBB Spheroids

HA and HBVP were detached using 0.05% trypsin/EDTA (ThermoFisher Scientific) while hCMEC/D3 cells were harvested with 0.25% trypsin/EDTA. Single-cell suspensions were prepared in warm SM and mixed in an equal proportion 1:1:1 ratio to yield 1000 cells per microwell. Suspensions were seeded at 60 μL per well, followed by the addition of 150 uL of pre-warmed SM after 20 minutes. Spheroid self-assembly proceeded over 48 hours at 37°C with 5% CO_2_ for 48 h (with a medium refresh after 24 hours).

### Antibody Design

Construct design was based on a human IgG1 backbone incorporating modified antigen-binding domains. To reduce Fc-mediated effector functions, the heavy chains were engineered with LALA-PG mutations (L236A, L237A, and P331G)^60^. Correct heavy-chain heterodimerization was guided by introducing knob-into-hole substitutions (knob: T366W; hole: T366S, L368A, Y407V) into the CH3 domain, as previously described^61^. Variable heavy (VH) and light (VL) chain sequences targeting PODXL were retrieved from a published patent disclosure selected on the accessibility of cell-based characterization data (WO 2015/05831; PODXL_AB-1).

### Antibody expression and purification

Monospecific antibody constructs were produced by transient transfection in HEK cells (Thermo Fisher Scientific, Cat# A14527). Recombinant antibodies were isolated through a sequential two-step purification scheme: primary capture via affinity chromatography (MabSelect SuRe, Cytiva, Cat# 10064394), followed by preparative size-exclusion chromatography (SEC; Superdex 200, Cytiva, Cat# 28989336) to yield monomeric species. Purified proteins underwent comprehensive quality control assessment using analytical SEC, hydrophobic interaction chromatography (HIC), capillary electrophoresis–sodium dodecyl sulfate (CE-SDS), mass spectrometry (MS), UV/Vis spectrophotometry, and endotoxin quantification assays. The produced antibodies were concentrated and stored at −20°C.

### AAV and transgene design

The HRP-transmembrane bound expressing AAV vector cassettes were fully synthesized and subcloned at GenScript. The synthesized genetic sequence contained the start of the promoter to the transgene stop codon and was subsequently subcloned into an AAV vector backbone containing AAV2 ITRs, WPRE element and a human growth hormone PolyA signal. The transgene design incorporates the HRP followed by a GSSG linker and the transmembrane domain from the mouse Neural Cell Adhesion Molecule (NCAM), identified with TMHMM2.0 software (https://services.healthtech.dtu.dk/services/TMHMM-2.0/). The CDH5 promoter has been previously described^62^ and included a combination of a Short Tie2 intron + CMV enhancer + Cdh5 promoter. The variants with ubiquitous expression were driven by the short CAG promoter (CMV enhancer + chicken beta-actin promoter). All AAV viruses were produced with the AAV vectors in combination with the BI30^29^ capsid or PhP.eB^63^ at Revvity.

### Classic surface biotinylation of brain endothelial cells *in vitro*

Pierce^TM^ Cell Surface Biotinylation kit (A44390; ThermoFisher Scientific) was used as described in the manufacturer’s protocol. Sulfo-NHS-SS-biotin was dissolved in sterile, ice-cold PBS-/-, and cells were incubated in the biotinylation solution or PBS-/- for 15 minutes at 4°C. Cell surface biotinylation was terminated by washing cells with a quenching solution containing 50mM Tris-HCl. Cells were either fixed for 15 minutes with ice-cold 4% PFA for fluorescence staining, or lysed in RIPA buffer (89900; ThermoFisher Scientific) supplemented with Halt^TM^ protease and phosphatase inhibitor (78440; ThermoFisher Scientific) for western blot analysis.

### *In vivo* biotin perfusion

*In vivo* biotin perfusion was performed as previously described with small modifications^25,26^. EZ-Link Sulfo-NHS-SS-Biotin (#21331, ThermoFisher Scientific) was dissolved in sterile PBS-/- at a concentration of 2mg/mL. Wildtype C57BL/6 mice were first anesthetized with pentobarbital and transcardial perfusion with sterile PBS-/- was performed through a peristaltic pump at a constant rate of 2mL/min for 5 minutes to remove blood. This was followed by biotin perfusion or PBS-/- perfusion (vehicle control) at 2mL/min for 5 minutes, with an additional 5 minutes incubation period. Mice were subsequently perfused with a quenching solution containing 50mM Tris-HCl in sterile PBS-/- at a flow rate of 2mL/min for 5 minutes. Brains were snap frozen for biochemical validation, or the mice were further perfused and fixed with 4% paraformaldehyde (PFA) for immunofluorescence staining.

### Magnetic-activated cell sorting (MACS) of mouse endothelial cells and ex vivo surface biotinylation

#### Gentle dissociation of whole mouse brain

Gentle whole brain dissociation was adapted from published protocol^64^. Mice were perfused with ice-cold PBS for 5 minutes, and freshly harvested brains were finely minced into 1x1mm cubes and are dissociated in 3.3mg/mL collagenase/dispase (11097113001; Sigma-Aldrich) solution at 37°C for 40 minutes with constant rotation. The brain homogenate was then triturated with 0.5mg/mL DNAse solution, before gradient centrifugation in 22% Percoll solution (P1644; Sigma-Aldrich) at 560g for 10 minutes at 4°C to remove myelin. The pelleted brain cells were resuspended into a single cell suspension to give the whole brain “input” fraction for downstream analyses, or were proceeded with magnetic-activated cell sorting (MACS) of CD31-positive brain endothelial cells and ex vivo surface biotinylation.

#### MACS brain endothelial cell isolation and on-column surface biotinylation

Resuspended brain cell suspension was incubated with mouse CD31 microbeads (130-097-418; Miltenyi Biotec) to isolate and enrich BEC per manufacturer’s instructions. Cells were rinsed to remove unbound microbeads and applied to the magnetic LS column (130-042-401; Miltenyi Biotec), the flowthrough was collected as the CD31-negative, non-BEC column. On-column biotinylation was performed by applying a biotinylation solution containing EZ-Link Sulfo-NHS-SS-Biotin (#21331, ThermoFisher Scientific) in ice-cold PBS-/- to the LS column for 15 minutes, and the column was rinsed with ice-cold Tris-HCl buffer to terminate cell surface biotinylation. The flowthrough fraction was also incubated with the biotinylation solution for 15 minutes on ice to biotinylate non-BEC cells. The biotinylated CD31-positive brain endothelial cells were collected by plunging the collection syringe. Non-biotinylated CD31-positive (eluate) and -negative (flowthrough) fractions were collected in parallel. All fractions were processed accordingly for biochemical validation, flow cytometry and/or mass spectrometry analysis.

#### Peripheral organ dissociation using gentleMACS Octo Dissociator

Miltenyi Lung (130-095-927; Miltenyi Biotec) and Liver (130-105-807; Miltenyi Biotec) Dissociation kits were used to dissociate the organs as per manufacturer’s instructions and with further adaptations from published protocols^65,66^. Mice were perfused with ice-cold PBS for 5 minutes, and the lungs and liver were collected in gentleMACS C tubes (130-093-237; Miltenyi Biotec) and dissociated in gentleMACS Octo Dissociator at 37°C using pre-defined programmes. Tissue suspensions were pelleted and resuspended into cell single suspension to give whole lung or liver “input” fractions for downstream analyses, or were proceeded with magnetic-activated cell sorting (MACS) of CD31-positive brain endothelial cells and ex vivo surface biotinylation.

#### MACS peripheral endothelial cell isolation and on-column surface biotinylation

Resuspended lung or liver cell suspension was incubated with mouse CD45 microbeads (130-052-301; Miltenyi Biotec) as per manufacturer’s instructions. Cells were rinsed to remove unbound microbeads and applied to the magnetic LS column (130-042-401; Miltenyi Biotec) to collect the CD45-depleted flowthrough fraction. The CD45-depleted lung or liver suspension was incubated with mouse CD31 microbeads (130-097-418; Miltenyi Biotec) to enrich and isolate endothelial cells, followed by on-column surface biotinylation of CD31-positive endothelial cells as described above. Non-biotinylated CD31-positive (eluate) and -negative (flowthrough) fractions were collected in parallel. All fractions are processed accordingly for biochemical validation, flow cytometry and/or mass spectrometry analysis.

#### AAV transduction and AAV/HRP-mediated cell surface labeling *in vitro*

24 hours after plating, bEnd.3 and hcMEC/D3 cells were transduced with the AAV constructs encoding the HRP-HA transgene at low (50K), medium (100K) or high (500K) MOIs. To ensure maximal transgene expression, cell surface labeling experiment was performed 5 days post-transduction with reference to previous publications^67,68^. Cells were incubated in a biotinylation reaction containing 100 µM biotin-tyramide (BxxP; SML3484, Sigma-Aldrich) and 0.003% hydrogen peroxide (H_2_O_2_; H1009, Sigma-Aldrich) in HBSS for 1 minute at room temperature to induce HRP-mediated cell surface biotinylation; reaction control cells received only BxxP but not H_2_O_2_. Cells were washed twice with a quenching solution containing 200µM Trolox in HBSS prior to 4% PFA fixation for immunofluorescence staining, or lysed in in RIPA buffer (89900; Thermo Fisher Scientific) supplemented with Halt^TM^ protease and phosphatase inhibitor (78440; Thermo Fisher Scientific) for biochemical validation.

### *In situ* HRP-mediated surface labeling in acute brain slices

Wild type C57BL/6N mice were deeply anesthetized with pentobarbital. Following rapid decapitation, acute coronal brain slices of 200 µm thickness were obtained using a Leica vibratome and collected in ice cold Hibernate-A medium. Slices were then transferred to pre-warmed artificial cerebrospinal fluid (ACSF) containing in mM: 126 NaCl, 2.5 KCl, 1.25 NaH2PO4, 26 NaHCO3, 10 D-glucose, 2.5 CaCl2, 1.5 MgCl2, and were allowed to recover for 30 minutes at 37℃ in a cell culture incubator with an atmosphere of 5% CO2 and 95% O2. Following recovery and calibration, slices were incubated for 60 minutes in ACSF containing 100 µM BxxP prior to proximity labeling reaction.

Proximity labeling was initiated by adding H_2_O_2_ into the BxxP solution to a final concentration of 0.003%, and slices were incubated in the reaction solution for 5 minutes. To terminate the biotinylation reaction, slices were washed three times with a quenching solution containing 100µM Sodium Ascorbate and 200µM Trolox. In reaction control, brain slices were treated with all other compounds except H_2_O_2_, and transduction control slices (no AAV) received all compounds. Finally, slices were either fixed in 4% PFA for one hour for histology experiments or snap frozen in liquid nitrogen for biochemical readouts or mass spectrometry analysis.

### Internalisation Assay on iCE-BECs

Six-well plates were coated with Fibronectin (F0895-2MG; Sigma-Aldrich, 10 μg/mL) and Vitronectin (SRP3186; Sigma-Aldrich, 2.5 μg/mL) diluted in distilled water. iCE-BECs were differentiated from iPSCs as described previously^30^. Cryopreserved iCE-BECs were rapidly thawed in VascuLife medium and centrifuged. The cell pellet was resuspended in BBB Identity Acquisition medium (referred to as VL+FA medium) -comprising VascuLife VEGF Endothelial Medium (LL-0003; Lifeline Cell Technology) supplemented with iCell Endothelial Cells Medium Supplement (M1019; FujiFilm Cellular Dynamics) instead of kit FBS, and 10 mL L-Glutamine LifeFactor. The medium was freshly supplemented with 4 μM CHIR-99021 (13122; Cayman Chemical), 5 μM SB-431542 (72234; Stemcell Technologies), and 50 nM cAMP (ab120424; Abcam). Cells were seeded at 300,000 cells/well and incubated at 37°C, 5% CO2 for 2 days.

On Day 2, a Poly-D-Lysine 96-well plate (354640; Corning) was coated with Fibronectin and Vitronectin as described above. Cells were detached using TrypLE, centrifuged, resuspended in VL+FA medium, and seeded at 10,000 cells/well into the coated 96-well plate before incubating at 37°C for 24 h.

On Day 3, at ∼70% confluency, antibodies (see Supplementary Table) were applied at 10 μg/mL in VL+FA medium for 120 min. After washing twice with PBS, cells were fixed with 100 μL ice-cold 4% PFA (15710; Electron Microscopy Sciences) for 20 min. Wells were filled with 200 μL PBS, sealed with Parafilm, and stored at 4°C.

On Day 4, cells were washed with PBS and permeabilized with 4% gelatin (G7041; Sigma-Aldrich) and 0.1% Saponin (84510; Sigma-Aldrich) in PBS for 10 min at room temperature (RT). Fluorescently labeled secondary antibodies (see Supplementary Table) and Phalloidin-Atto-647 (65906; Sigma-Aldrich, 1:250) were applied for 2 h at RT in PBS with 0.4% gelatin and 0.01% saponin. Nuclei were counterstained with DAPI (D9542; Sigma-Aldrich) for 10 min at RT. Representative images were acquired using an Opera Phenix High-Content Imaging System (PerkinElmer) at 63× magnification. Identical acquisition and analysis settings (Harmony 5.3) were applied across all images and secondary antibody controls.

### Transcytosis Assays

#### hcMEC/D3

Transcellular transport kinetics across brain endothelial barriers were evaluated using an adapted transwell system as described previously^69,70^. Human brain microvascular endothelial cells (hcMEC/D3; SCC066, Sigma-Aldrich) were seeded at 8x10^3^ cells per insert onto 12-well transwell inserts with a permeable membrane (9310402, cellQART, SABEU GmbH) pre-coated with 50 µg/ml rat tail collagen type I (354236, Corning) and 50 µg/ml fibronectin (33016-015, Gibco). Monolayers were cultured for 12 days to establish a tight monolayer of hcMEC/D3 cells. Barrier confluence was validated via functional tracer exclusion using Lucifer Yellow fluorescent dye (L0259, Sigma-Aldrich).

For transcytosis measurements, TfR and PODXL-binding antibodies were applied to the apical chamber at 20 µg/ml and incubated for 1 hour at 37°C to facilitate target engagement and endocytosis. To remove non-internalized antibodies, a pulse-chase protocol was implemented: apical and basolateral chambers were washed five times with PBS+/+ supplemented with 10% FCS, and inserts were transferred to fresh receiver plates containing complete cell culture medium. At designated chase intervals (0, 1, 5, 24, 48, and 72 hours), samples were collected from the apical compartment (recycled fraction), basolateral compartment (transcytosed fraction), and cell lysates (RIPA-solubilized intracellular fraction). Samples were stored at -80°C prior to analysis.

#### Spheroids

Following 48h of assembly, spheroid arrays were treated with TfR and PODXL-binding antibodies or an isotype-matched human IgG control in SM for 4 hours at 37°C with 5% CO_2_. Unbound antibodies were removed through thorough washes with warm SM. Spheroids were fixed with 4% para-formaldehyde (PFA) for 20 min at room temperature (RT), washed with DPBS, and subsequently permeabilized and blocked using 0.6% Triton-X + 10% donkey serum in DPBS for 1 hour at RT. Spheroids were then transferred to Eppendorf protein LoBind tubes for staining. Spheroids were then incubated 1 hour at RT with a donkey anti-human Fcɣ (H+L) AF488 antibody (709-545-098, Jackson ImmunoResearch) and DAPI in dilution buffer containing 0.1% Triton-X + 10% donkey serum in DPBS. Finally, the samples were washed again in a washing buffer containing 0.1% Triton in DPBS, transferred to cover glasses, and mounted. Spheroids were imaged using a Leica DMi8 Thunder microscope using a HC PL FLUOTAR 20x/0,55 PH2 dry objective (Leica).

### Cell/Tissue lysis and protein enrichment

#### Cell samples

Brain endothelial cells were lysed with RIPA buffer supplemented with Halt^TM^ protease and phosphatase inhibitors, and biotinylated proteins were enriched as per manufacturer’s instructions prior to western blot. Briefly, cell lysates were incubated with NeutrAvidin^TM^ agarose beads (A44390; Invitrogen) for 30 minutes at room temperature with constant rotation. After centrifugation, the unbound fraction was collected separately, and the bound fraction was eluted from the beads in the presence of 10mM dithiothreitol (DTT) for 30 minutes at room temperature with constant shaking.

#### Tissue samples

300 µL of RIPA lysis buffer supplemented with 0.2% SDS and Halt^TM^ protease and phosphatase inhibitors was added per brain slice. The tissue and buffer were transferred to 0.5 mL Precellys tubes for tissue dissociation using Precellys Evolution Touch Homogenizer (Bertin Technologies). Following dissociation, samples were briefly vortexed and transferred to new 1.5 mL Protein LoBind tubes for mechanical sonication at 4℃ (Branson 1800) using a pulsed protocol (30 seconds ON/30 seconds OFF) repeated 30 times. To ensure complete solubilisation, lysates were heated at 95℃ for 5 minutes and immediately cooled on ice for 1 minute. Lysates were clarified by rotation at 4℃ for 30 minutes, followed by centrifugation at maximum speed (15,000 rpm) for 30 minutes at 4℃. The supernatant was collected and 250 µL was allocated for streptavidin enrichment (see below), while the remaining 50 µL was reserved as the “lysate input” for biochemical analysis.

Biotinylated proteins were enriched from tissue lysates using 30 µL of Pierce streptavidin magnetic beads (88816; Invitrogen) per homogenised brain slice sample. Beads were washed twice with RIPA buffer and then incubated with the post-centrifugation lysates on a rotator overnight at 4℃. On the following day, the bead-bound biotinylated fraction was collected by placing the tubes on a magnetic rack (LSKMAGH; Sigma-Aldrich), and the supernatant containing non-biotinylated fraction was removed. Beads were subjected to stringent washing conditions to remove non-specific binding, including two washes with RIPA buffer, single washes in the sequence of 1M KCl, 0.1M Na2CO3, and 2M Urea in 10 mM Tris-HCl, and two final washes with RIPA buffer. For biochemical analysis, biotinylated proteins were eluted by heating the beads at 95℃ for 10 minutes in 20 µL of 2x Laemmli loading buffer (1610737; Bio-Rad) supplemented with 20 mM dithiothreitol (DTT, A39255; Thermofisher Scientific) and 2 mM biotin.

### Western Blot

10% gels Mini-PROTEAN TGX stain-free protein gels (4568035; Bio-Rad) were used for PAGE electrophoresis following the manufacturer’s protocol. Proteins were transferred onto 0.2 μm nitrocellulose membranes (1704159; Bio-Rad) and the membranes were blocked in 5% skimmed milk in TBST (Tris-buffered saline with 0.1% Tween; Bio-Rad) for 1 hr at room temperature with constant shaking. To detect proteins of interest, membranes were incubated with primary antibodies diluted in 1% bovine serum albumin (BSA) in TBST at 4℃ overnight with constant shaking. Membranes were further incubated with horseradish peroxidase (HRP)-conjugated secondary antibodies on day 2 for 1 hr at room temperature. To confirm protein biotinylation, membranes were incubated with HRP-conjugated streptavidin (1:2000; N100, Invitrogen) for 1hr at room temperature. Pierce^TM^ ECL western blotting substrate and ChemiDoc Imaging System were used for chemiluminescence development and detection.

Primary antibodies used for western blot included goat anti-mouse CD31 (1:500; AF3628, R&D Systems), goat anti-mouse PDGFRβ (1:500; AF1042, R&D Systems), rabbit anti-GFAP (1:2000; ab7260, Abcam), goat anti-VE-cadherin (1:1000; AF1002, R&D Systems), rabbit anti-HA tag (1:1000; 3427, Cell Signaling Technology), mouse anti-GAPDH (1:2000; MAB374, CHEMICON, Sigma-Aldrich), mouse anti-◻ actin (1:1000; ab8226, Abcam), rabbit anti-HPRT (1:1000; ab109021, Abcam). HRP-conjugated secondary antibodies were used at 1:2000: donkey anti-rabbit antibody (1:2000; 7074, Cell Signaling Technology), donkey anti-mouse antibody (1:2000; 7076, Cell Signaling Technology) and donkey anti-goat antibody (1:2000; a16005, Invitrogen).

### Flow cytometry

Flow cytometry analysis was performed to quantify and compare the percentage of CD31-positive endothelial cells in different fractions from the brain, lungs and liver. Single cell suspension was incubated with Alexa Fluor 488 anti-mouse CD31 antibody (1:50; FAB3628G, R&D Systems), BUV805 anti-mouse CD41 (1:200; 741966, BD Biosciences), BUV805 anti-mouse CD45 (1:200; 748370, BD Biosciences) and Zombie NIR viability dye (1:200; 423106, BioLegend) for 30 minutes in dark at room temperature. To confirm biotinylation, cell suspension was incubated with Alexa Fluor 647 streptavidin (1:1000; S32357, Invitrogen) for 30 minutes in the dark. Stained cells are measured by CytoFLEX flow cytometer and recorded events are analysed by FlowJo_v10.

### Human IgG Quantitative Chemiluminescent Sandwich ELISA

PODXL and TfR antibody concentrations across compartmental fractions were quantified using a high-sensitivity sandwich ELISA. High-binding 384-well Maxisorp microplates (460372, Thermo Fisher Scientific) were coated overnight at 4°C with 1 µg/ml AffiniPure Goat Anti-Human IgG Fcγ-specific capture antibody (109-005-098, BIOZOL). Standard curves of 0.0004 to 25 ng/ml were generated using the respective TfR or PODXL antibodies. The apical, basolateral and lysate samples were titrated to up to 1:729 dilutions and incubated for 2 hours at room temperature under orbital shaking at 450 rpm.

Immobilized complexes were incubated sequentially with 50 ng/ml biotinylated goat anti-human IgG F(ab’)2 (109-066-097, BIOZOL) for 1 hour followed by 10 ng/mL streptavidin-poly-HRP40 conjugate (65R-S104PHRP, Fitzgerald) for 20 minutes. Plates were washed four to six times with PBST using an automated BioTek 405 Select plate washer (Agilent Technologies) between incubation steps. Chemiluminescent signals were induced using SuperSignal™ ELISA Pico Chemiluminescent Substrate (37069, Thermo Fisher Scientific) and chemiluminescence was detected with Tecan Infinite F200. The concentration of recycled, transcytosed and intracellular PODXL and TfR were interpolated via a four-parameter logistic dose-response fit to the respective standard curve. The total mass in each compartment was calculated by scaling the mean concentration of titrated replicates to the respective compartment volume.

### Mini Tissue Clearing

200 µm thick coronal brain slices were cleared for confocal imaging following a protocol adapted from Pfau et al^71^. Briefly, slices were delipidized for one hour at room temperature by immersion in SiBP buffer containing: 200 µM Na2HPO4, 0.08% sodium dodecyl sulfate, 16% 2-methyl-2-butanol, 8% 2-propanol in H2O (pH 7.4)). Next, slices were blocked in B1N buffer containing 0.1% Triton X-100, 2% glycine, 0.01% 10 N sodium hydroxide, 0.008% sodium azide in H2O. Following blocking, primary antibodies were diluted in PTxwH buffer (0.1% Triton X-100, 0.05% Tween-20, 0.002% heparin (w/v), 0.02% sodium azide in PBS) at the desired concentration and slices were incubated for 24 hours at room temperature on a shaker. Next, slices were washed three times for one hour in PTxwH buffer prior to incubation with secondary antibodies. Secondary antibodies were again diluted in PTxwH buffer and slices were incubated for 24 hours at room temperature on gentle shaking. Slices were then washed three times for one hour and one time overnight with PTxwH buffer. For further delipidization, samples were immersed in SBiP buffer for one hour. Next, samples were washed twice in 0.5 mM Na2HPO4 for 5 minutes and 10 minutes, twice in PB buffer (16 mM Na2HPO4, 4 mM NaH2PO4 in H2O) for 5 minutes and 10 minutes and finally twice in PTS solution (75% PB buffer, 25% 2,2’-thiodiethanol) again for 5 minutes and 10 minutes. Slices were then equilibrated with ACB-Z gradient buffer for one hour in ACB-Z-X1(75% PTS buffer, 25% ACB-Z buffer), and one hour in ACB-Z-X2 (75% ACB-Z buffer, 25% PTS buffer). Slices were then mounted onto glass slides with ProLong Glass Antifade Mountant with a matching refractive index of 1.52. Samples were stored at 4°C until imaging.

### Immunofluorescence staining

#### Antibodies and probes

| Antibody | Source | Catagloue | Dilution |
|---|---|---|---|
| Goat anti-PECAM-1/CD31 | R&D | Cat#: af3628 | 1:50 |
| Rabbit anti-HA | Cell Signaling | Cat#: 3724 | 1:200 |
| Goat anti-PDGFRβ | R&D | Cat#: af1042 | 1:50 |
| Mouse anti-SMA-Cy3 | Sigma | Cat#: c6198 | 1:100 |
| Rabbit anti-Aquaporin4 | Sigma | Cat#: ab3594 | 1:100 |
| Rabbit anti-Mfsd2a | Cell Signaling | Cat#: 80302T | 1:100 |
| Goat anti-BCAM | R&D | Cat#: af8299 | 1:100 |
| Rabbit anti-ITGB1 | Abcam | Cat#: ab30394 | 1:100 |
| Mouse anti-TFR1/CD71 | Thermo Fisher | Cat#: 13-6800 | 1:100 |
| Rabbit anti-CD98hc | Abcam | Cat#: ab303511 | 1:200 |
| Goat anti-PECAM-1/CD31-AF488 | R&D | Cat#: FAB3628G | 1:100 |
| Goat anti-LDLR | R&D Systems | Cat#: AF2148 | 10 ug/ml |
| Rabbit anti-TfR1 | Cell Signaling | Cat#: 13113S | 10 ug/ml |
| Human anti-PODXL | Roche | Produced in house as described below | 10 ug/ml |
| Rabbit anti-TSPAN5 | Abcam | Cat#: ab236881 | 1:100 |
| Rabbit anti-SLC7A1 | Sigma | Cat#: HPA039721 | 1:50 |
| Rabbit anti-PTPRJ | Sigma | Cat#: HPA006026 | 1:100 |
| Rabbit anti-PTPRJ | Cell Signaling | Cat#: 28386S | 10 ug/ml |
| Rabbit anti-Glut-1 | Abcam | Cat#: ab115730 | 1:200 |
| Mouse anti-CD31 (PECAM-1) | Sigma | Cat#: P8590-.2ML | 1:100 |
| Rat anti-SLC7A1-PE | BD Biosciences | Cat#: 569718 | 10 ug/ml |
| anti-GLUT1-AF647 | EMD Millipore | Cat#: 07-1401-AF647 | 1:100 |
| streptavidin-AF647 | Invitrogen | Cat#: S32357 | 1:500 |
| streptavidin-AF488 | Invitrogen | Cat#: S11223 | 1:500 |
| Phalloidin-Atto 647N | Sigma-Aldrich | Cat#: 65906 | 1:500 |
| Donkey anti-Rabbit IgG-Cy3 | Jackson ImmunoResearch | Cat#: 711-165-152 | 1:200 |
| Donkey anti-Rabbit IgG-AF488 | Jackson ImmunoResearch | Cat#: 711-545-152 | 1:200 |
| Donkey anti-Goat IgG-Cy3 | Jackson ImmunoResearch | Cat#: 705-165-003 | 1:200 |
| Donkey anti-Goat IgG-AF488 | Jackson ImmunoResearch | Cat#: 705-545-003 | 1:200 |
| Donkey anti-Mouse IgG-Cy3 | Jackson ImmunoResearch | Cat#: 715-565-151 | 1:200 |
| Donkey anti-Mouse IgG-488 | Jackson ImmunoResearch | Cat#: 715-545-150 | 1:200 |

#### Immunocytochemistry

##### Monolayer cellular staining

For immunocytochemistry, 4% PFA fixed cells were blocked in 5% normal donkey serum in PBS containing 0.1% Triton-X (PBS-T) at room temperature for 1hr, followed by incubation with primary antibodies overnight at 4°C. On day 2, staining with secondary antibodies, probes and DAPI was performed in blocking solution for 1 hr at room temperature in the dark.

### 3D BBB spheroids staining

Fixed spheroids were collected from microwell plates using a washing buffer (DPBS with 0.1%Triton-X) and transferred into 1.5-mL Protein LoBind tubes. Spheroids were allowed to settle for 2–3 min, after which the supernatant was aspirated. Samples were incubated in the dark for 1 h at RT on an orbital shaker with Alexa Fluor 488-conjugated anti-human Fc gamma (H+L) secondary antibody (Jackson ImmunoResearch, Cat# 709-545-098) and DAPI (1 μg/mL; Sigma-Aldrich). After washing in DPBS with 0.1%Triton-X spheroids were transferred to coverslips and mounted using Fluoromount (Electron Microscopy Sciences).

### Immunohistochemistry (mouse)

For mouse histology, mice were perfused with 4% PFA and necropsies were performed to extract brains, livers and lungs. Tissue was cryoprotected in a two-steps protocol, first through immersion in 15% sucrose overnight at 4°C, next in 30% sucrose for 24 hours at 4°C. Following cryoprotection, tissue samples were embedded in NEG-50 and frozen in liquid nitrogen. Subsequently, 20µm thick slices of tissue were cryosectioned and mounted on glass slides. Slides were delipidized for 30 minutes with SBiP buffer (200 µM Na2HPO4, 0.08% sodium dodecyl sulfate, 16% 2-methyl-2-butanol, 8% 2-propanol in H2O (pH 7.4)) at room temperature. Next, tissue was permeabilized for 15 minutes with PBS containing 0.3% Triton-X, and blocked for 1 hr in 5% Normal Donkey Serum in PBS containing 0.1% Triton-X (PBS-T) at room temperature. Primary antibodies were diluted in blocking solution and incubated overnight at 4°C. On day 2, slides were washed four times for 8 minutes with PBS-T. Secondary antibody and DAPI (D1306; Thermofisher Scientific) incubation was carried out in blocking buffer for 1hr at room temperature. Finally, slides were washed two times for 8 minutes in PBS-T and two times for 5 minutes in PBS and mounted with ProLong Gold Antifade Mountant (P36934; ThermoFisher Scientific).

### Immunohistochemistry (human brain samples)

Human post-mortem brain tissue was obtained from the Netherlands Brain Bank (NBB, Netherlands Institute for Neuroscience, Amsterdam, The Netherlands; http://brainbank.nl). Prior to death, all donors gave written informed consent for brain autopsy and the use of tissue and clinical data for scientific research. All procedures of NBB were approved by the local ethical board of Amsterdam UMC (formerly known as VU Medical Center), Amsterdam.

Human brain tissue sections (fresh frozen, 20 µm, Superfrost Plus Adhesion Microscopy Slides, J1800AMNZ, Epredia) were processed for immunofluorescence using disposable Immunostaining Chambers (72110017, Epredia). Sections were post-fixed in 4% PFA for 15 min at room temperature and washed twice with PBS containing 0.1% Tween-20 (P1379, Sigma) (PBS-T). The tissue was permeabilized in SBiP buffer with SBiP buffer (200 µM Na_2_HPO_4_, 0.08% sodium dodecyl sulfate, 16% 2-methyl-2-butanol, 8% 2-propanol in H2O (pH 7.4) for 60 min at RT, washed twice with PBS-T, and briefly rinsed with 70% ethanol containing 0.1% Tween-20. Endogenous lipofuscin autofluorescence was quenched by incubating sections for 10 min in TrueBlack Lipofuscin Autofluorescence Quencher (23007; Biotium) diluted 1:20 in 70% ethanol with 0.1% Tween-20, followed by three PBS-T washes. Non-specific binding was blocked for 1 h at RT using a blocking buffer (10% normal donkey serum, 0.3 M glycine, and 0.1% Tween-20 in PBS).

Primary antibodies diluted in the blocking buffer were applied overnight at 4°C (Supplementary Table). On Day 2, sections were washed three times for 5 min in PBS-T and incubated for 2 h at RT with species-specific secondary antibodies (1:200) and DAPI (1 mg/mL, 1:2000; D9542; Sigma-Aldrich) diluted in blocking solution. Following two 8-min washes in PBS-T and three 5-min washes in PBS, slides were mounted with ProLong Diamond Antifade Mountant (P36961; Thermo Fisher Scientific), stored at 4°C, and imaged using a Leica Stellaris confocal microscope with a 40× objective.

### Microscopy

#### Confocal Imaging

To visualise stained cells (2D) and tissue sections, confocal imaging was carried out using an inverted Leica DMI8 Stellaris microscope. Regions of interest (ROIs) were acquired using a 40x oil or 63x oil immersion objective, with a numerical aperture (NA) of 1.40. Fluorescence excitation was achieved through a White Light Laser (WLL) and image acquisition was carried out using sequential line scanning at a speed of 600 Hz. Z-stacks covering the entire depth of each field of view at a step size of 2-10 µm were acquired, and maximum intensity projections were used for image analysis. Acquired images were processed with Imaris and ImageJ/Fiji. High-content cellular imaging for iCE-BECs and AAV-transduced brain endothelial cells was performed with Opera Phenix screening system (Revvity) using a 40x water objective. Spheroids were imaged on a Thunder Imager 3D Assay system (Leica Microsystems) equipped with a 20x/0.55 Ph2 dry objective. Dual-channel acquisition was configured for DAPI (excitation via UV laser) and Alexa Fluor 488 (488 nm laser). Z-stacks (8.5 μm total depth, 8 optical sections, 1.21 μm step size) were centered at the equatorial midplane of each spheroid. A minimum of 10 spheroids were captured per experimental condition. Out-of-focus light was removed using Leica’s Instant Computational Clearing (ICC) algorithm.

#### Quantitative Co-localisation Analysis with Blood Vessel Marker CD31

An in-house, quantitative fluorescence image workflow was implemented to characterise brain vascular targeting of the different AAV constructs and to quantify brain vasculature biotinylation from *in situ* cell surface labeling. Blood vessels were marked using the endothelial vessel marker CD31. Depending on the specific experimental conditions, targeting signals were defined as either HA-tag or streptavidin. The raw multi-channel ‘.ims’ image arrays underwent data pre-processing, wherein maximum intensity Z-projections were first derived for both target signaling channels across spatial dimensions. To accurately partition structural boundaries, varying pixel intensity thresholding criteria were mapped and the optimal criterion was selected for each channel. CD31 masks were derived by the otsu method, HA masks were derived by the triangle method, and streptavidin masks were derived by the yen method. The final colocalisation metrics were calculated as the ratio of the overlap between CD31 masks and targeting signal masks over total CD31 masks.

#### Quantitative Image Analysis of Spheroid Transcytosis Assay

The spheroid core was defined as the volume starting at approximatively 25 μm depth from the bottom of the organoid. Z-stacks covering a total depth of 8.5 μm were acquired for quantification. Quantification of AF488 was performed using a custom-made automated Fiji script that segments individual organoids and measures the mean fluorescence intensity of the maximum intensity projection within 75% of the cross-section area at the spheroid core.

The code for the script is available at: https://github.com/phagozyt/Fiji/blob/fb365d7c1275a6b013dc32b982504dfef9653d42/MIP75RO. Briefly, multi-channel Z-stacks were projected as maximum intensity projections (MIP) and separated into individual channels. A binary mask was generated from the DAPI MIP via automated intensity thresholding to demarcate spheroid boundaries. The resulting region of interest (ROI) was geometrically concentric-scaled to 75% of its original footprint to restrict quantification exclusively to the core region while omitting the outer endothelial boundary. Mean fluorescence intensity (488 nm channel) was calculated as raw integrated density normalized to ROI surface area (μm^2^).

### Mass Spectrometry

After enrichment of the biotinylated proteins on streptavidin magnetic beads, the beads were resuspended in denaturing buffer (1% (w/v) sodium deoxycholate, 10 mM tris(2-carboxyethyl)phosphine, 40 mM chloroacetamide, 100 mM Tris, pH 8.5) and incubated at 60°C for 10 minutes (min). Samples were transferred to new tubes and subjected to trypsin digestion at 37°C for 3 hours. The resulting peptides were purified using stage-tip solid-phase extraction and subsequently dried via vacuum centrifugation.

Peptides were reconstituted in a solution of 2% Acetonitrile (ACN) and 0.5% Formic acid (FA). A total of 1 µg of peptides was analyzed by liquid chromatography (LC) using a nano capillary system (Vanquish Neo, Thermo Scientific). Chromatographic separation was achieved on a C18 reverse-phase nano-high-performance liquid chromatography (nano-HPLC) column connected to a mass spectrometer (Orbitrap Exploris™ 480 or Orbitrap Ascend™ Tribrid, Thermo Scientific) via electrospray ionization.

The Data-Independent Acquisition (DIA) method consisted of one full-range MS1 scan from 340 to 1210 m/z at 120,000 resolution, utilizing a custom Automatic Gain Control (AGC) target and a maximum injection time of 20 ms. Subsequently, 28 DIA segments were acquired at 15,000 resolution, with a standard AGC target and a maximum injection time of 20 ms. High-Energy Collisional Dissociation (HCD) fragmentation was set with normalized collision energy optimized for each segment. All spectra were recorded in profile mode.

Raw files were processed using Spectronaut 20 software. The experimental settings were based on the BGS Default SNE for a library-free DIA search, without imputation or normalization. Default settings included a 1% false discovery rate (FDR) control at both the peptide and protein levels. The mass spectrometric data were specifically analyzed using the Pulsar search engine, as implemented in Spectronaut software, maintaining a 1% FDR on peptide and protein levels. The search engine utilized either a human UniProt FASTA database (*Homo Sapiens*, 2022 07 01) or a mouse FASTA database (*Mus Musculus*, 2022 07 01). Search parameters allowed for a maximum of two missed cleavages and included variable modifications for *N*-terminal acetylation and methionine oxidation.

### Proteomics data analysis

#### Hierarchical clustering of cellular component GO terms to define “surface” vs. “non-surface” proteins

To robustly classify identified proteins as either "surface" or "non-surface," we queried Gene Ontology (GO) Cellular Component annotations using the ‘org.Hs.eg.db’ (human) and ‘org.Mm.eg.db’ (mouse) databases. We established specific "seed" GO terms indicative of surface localisation: "cell surface" (GO:0009986) and "plasma membrane" (GO:0005886). We then iteratively extracted all hierarchical offspring terms originating from these seeds using the ‘GOCCOFFSPRING’ database. Any protein whose accession mapped to this comprehensive list of GO terms was designated as a surface protein, while the remainder were classified as non-surface.

#### Hierarchical clustering of biology process GO terms to categorize protein functions

Protein functions were categorized by mapping them against GO Biological Process annotations. We focused on four main functional categories, guided by the following seed GO terms: "transmembrane transport" (GO:0055085), "receptor-mediated transcytosis" (GO:0006898), "cell-cell adhesion" (GO:0098609), and "signal transduction" (GO:0007165). For each category, we broadened the functional definition by incorporating all hierarchical offspring terms using the ‘GOBPOFFSPRING’ database. Proteins mapping to any of these expanded term clusters were aggregated into their respective functional categories.

#### Human-mouse ortholog conversion

To facilitate robust cross-species comparisons, mouse protein accessions and genes were systematically converted to their human orthologs. Initial mapping was conducted via the Ensembl BioMart database (using the ‘biomaRt’ R package) to match mouse Uniprot accessions to human ortholog symbols. For identifiers that failed this initial matching, a secondary conversion was executed utilizing the comprehensive Mouse Genome Informatics (MGI) Homology database (‘HOM_MouseHumanSequence.rpt’: https://www.informatics.jax.org/downloads/reports/HOM_MouseHumanSequence.rpt).

#### Pearson correlation analysis between datasets

To assess concordance and reproducibility across independent experiments and biological datasets, pairwise Pearson correlation bounds were calculated. log2-transformed abundance levels were used. Pairwise correlation coefficients and associated p-values were computed both globally (incorporating all matched proteins) and strictly across positive pairwise non-zero expression values (to circumvent inflation from zero-imputed missingness).

#### Differential protein expression analysis and volcano plot

Differential Protein Abundance analysis between comparative experimental conditions was evaluated with the ‘limma’ package in R to calculate t-statistics, log2 fold-changes (logFC), nominal p-values, and False Discovery Rate (FDR) adjusted p-values. The results were visualised in volcano plots, wherein log2-fold changes were plotted against -log10(nominal p-values), and examples of brain endothelial cell-specific surface proteins were annotated.

#### Geneset Enrichment Analysis (GSEA)

To identify overarching biological pathways among differentially expressed proteins, Geneset Enrichment Analysis was executed using the ‘piano’ package against GO: Biological Process (GO:BP) feature sets retrieved via ‘msigdbr’. Utilising the ‘runGSA’ function, Limma-derived nominal p-values were used as gene-level statistics and log2 fold-changes provided the expression directions. Pathways were queried using Fisher’s method for combining p-values (via ‘geneSetStat = "fisher"’). Significantly enriched pathways demonstrating mixed-directional up- or down-regulation were then identified based on an overall FDR-adjusted combined p-value threshold of < 0.05 or 0.2, depending on scenarios.

#### scRNA-seq integration for BEC-exclusive protein identification

To interrogate the cell-type identity of all detected surface proteins, an independent external single-cell RNA sequencing (scRNA-seq) atlas (Tabula Muris Senis, https://cellxgene.cziscience.com/collections/0b9d8a04-bb9d-44da-aa27-705bb65b54eb) was integrated. Cells within the atlas annotated specifically as ’endothelial’ and originating from ’brain’ tissue segments were isolated. Marker genes, which are presented in >5% of these identified BECs, were extracted. To integrate these findings with the proteomic readout, the identified mouse scRNA marker genes were translated to their human orthologs using the ‘gprofiler2::gorth’ pipeline. This standardized transcriptomic BEC signature layer was then mapped onto the surface proteomic datasets to flag brain endothelial cell-specific protein targets.

#### Identification of specifically enriched surface proteins from AAV-mediated cell surface labeling

To identify surface proteins selectively enriched in AAV, R brain slices, contrasts spanning multi-conditional designs (AAV, Reaction versus AAV, no Reaction; and AAV, Reaction versus no AAV, Reaction) were evaluated. The resulting abundance thresholds stemming from the ‘limma’ framework were then filtered with FDR<0.2, such that only surface proteins that are upregulated in AAV, R group with FDR <0.2 were considered to be specifically enriched and detected for subsequent analysis.

### Statistical analysis

Statistical tests and numbers of independent biological replicates were indicated in the figure legends. Graphpad Prism_v10 was used to determine the statistical significance of differences and plot graphs, two groups were compared by Welch’s t test, and multiple groups were compared using Kruskal-Wallis test followed by Dunn’s multiple comparison test. A two-tailed p value less than 0.05 was considered to be statistically significant. No statistical methods were used to determine sample sizes. Experimenters performing data collection and analysis were not blinded to experimental conditions.

## Author contributions

L.W. and U.H.L. conceived the project, designed the experiments and wrote the manuscript with input from all authors. M.B. performed experiments for the *in situ* surface proteomics approach, prepared figures and contributed to writing the manuscript. T.S. and T.W. performed the experiments underlying figures 6 A-E and contributed to manuscript writing. M.S. performed all analyses of proteomics and transcriptomic datasets. V.W. performed internalization experiments and stainings on human tissue and supported additional experiments. S.G. and A.A. performed and advised on mass spectrometry. C.M. designed viral constructs for the *in situ* surface proteomics approach. S.B. performed all *in vivo* experiments. C.Z. and C.S. performed experiments underlying figure 6F-G. M.P., R.V., A.I. and J.N. provided technical and conceptual guidance.

## Acknowledgements

We gratefully acknowledge Joachim Butzer, Christelle Zundel, Klara Schuth, Telma Lopes and Lorena Fabella for laboratory assistance, Juliane Siebourg and Balazs Banfai for providing the R proteomic package, as well as Felix Schumacher, Kerstin Hofer, Prof. Karl-Peter Hopfner and Gilbert di Paolo for their invaluable scientific guidance and support.

We express our deepest gratitude to the brain donors and their families, whose generous contributions made this research possible. We wish to thank the Netherlands Brain Bank (NBB, Netherlands Institute for Neuroscience, Amsterdam) for neuropathology assessment and providing the human post-mortem brain tissue and associated clinical data.

---

**Supplementary Figure 1.**
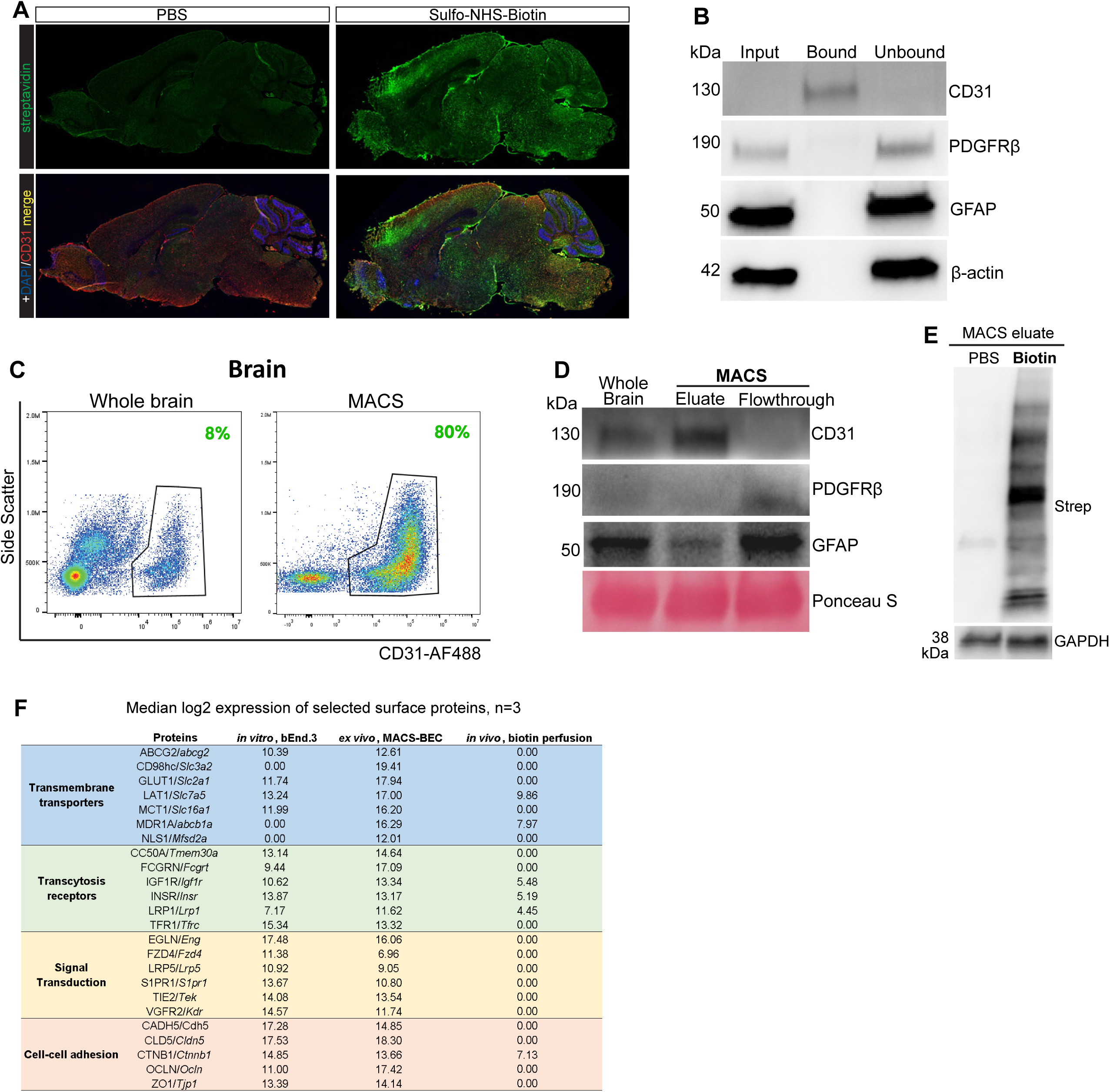
Validation of *in vivo* biotin perfusion and *ex vivo* surface biotinylation of mouse brain endothelial cells (accompanies Figure 2) **(A)** Immunofluorescence staining of streptavidin (green) and vessel marker CD31 (red) of mouse whole brain slice in PBS or Sulfo-NHS-biotin perfused mice. **(B)** Western blot validation of biotinylation and subsequent enrichment of BEC surface protein CD31 following biotin perfusion, while non-BEC markers and cytosolic protein (beta-actin) remain undetectable in the same fraction. Input: whole brain lysate after biotin perfusion; Bound: biotin perfusion fraction bound and enriched by streptavidin column; Flowthrough: biotin perfusion fraction not bound by streptavidin column. **(C)** Flow cytometry analysis of the percentages of CD31+ BECs in whole brain single cell suspension and after magnetic-activated cell sorting (MACS), to indicate the effective isolation of this cell type; also note the small, co-isolated CD31- population on the left. **(D)** Western blot confirming the enrichment of CD31 signal in the MACS eluate fraction, also note the same fraction displays weak GFAP signal; Ponceau S used as loading control. Whole brain: whole brain lysate; Eluate: MACS column captured and eluted fraction; Flowthrough: cellular fraction not bound to MACS column. **(E)** Western blot of streptavidin signal confirming effective biotinylation of MACS-enriched CD31+ population, GAPDH used as loading control. **(F)** Median log2 expression of selected surface proteins from in vitro, ex vivo and in vivo classic surface biotinylation experiments to highlight differential protein expressions. n=3 independent biological replicates for mass spectrometry proteomic analysis.

**Supplementary Figure 2.**
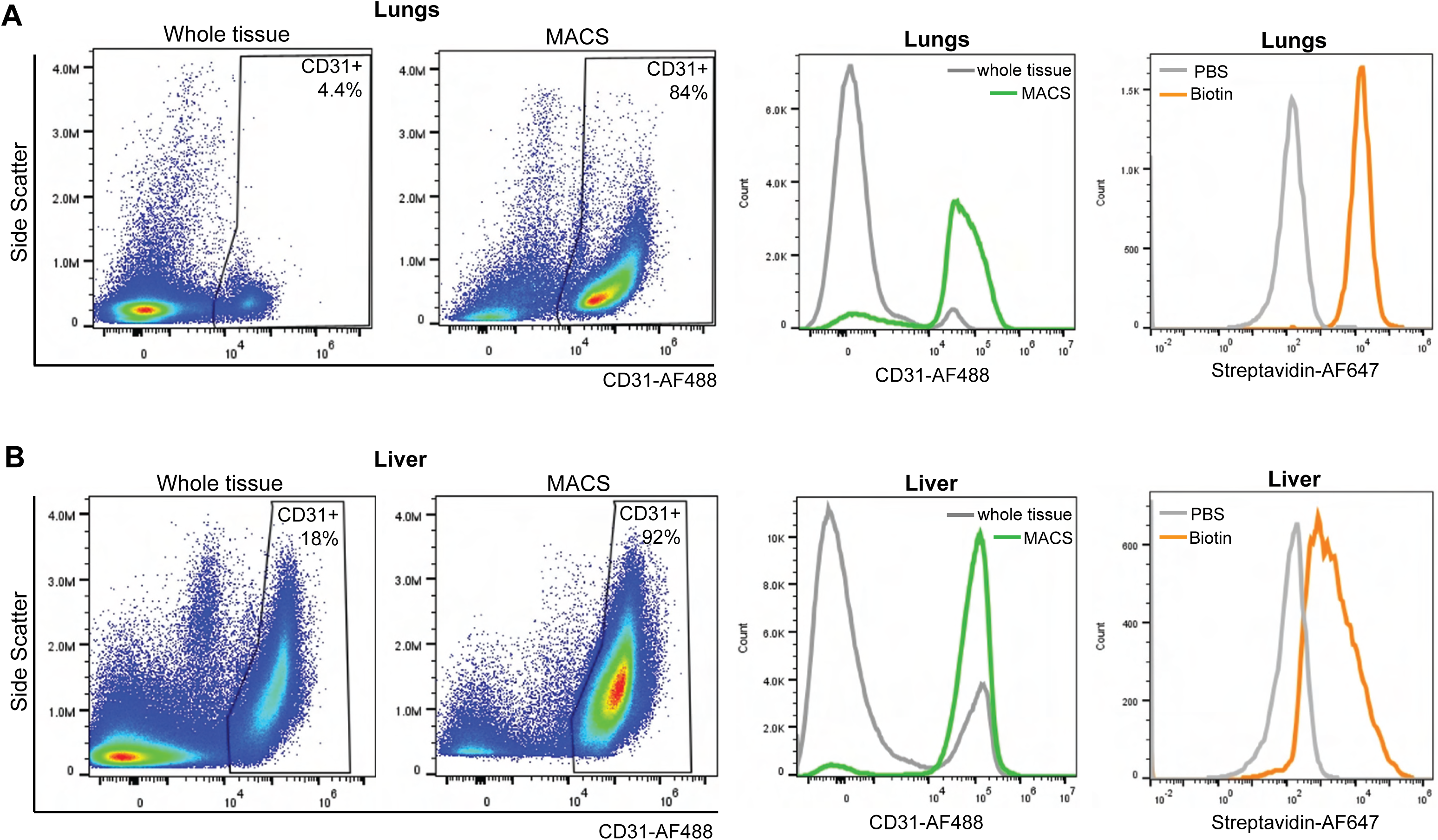
Characterisation of AAV-mediated vascular transduction and cell surface labeling of brain endothelial cells (accompanies Figure 3) **(A)** Above: western blot validation of HRP/HA transgene expression in mouse bEND.3 (left) and human hCMEC/D3 (right) 5 days after transduction with BI30-CAG-HRP or BI30-Cdh5-HRP at 500K MOI. GAPDH is used as loading control. Below: streptavidin labeling from HRP-mediated biotinylation reaction in bEnd.3 (left) and hCMEC/D3 (right). **(B)** Representative confocal images of HRP-mediated surface biotinylation in mouse bEnd.3 (left) and human hCMEC/D3 (right) visualised by streptavidin (green), nuclei are stained with DAPI (blue). Cells are transduced with BI30-CAG-HRP, BI30-Cdh5-HRP or Php.eB-Cdh5-HRP at increasing MOIs for 5 days. Magnification 40x, scale bar 50 µm. **(C-E)** Representative confocal images of mouse **(C)** brain, **(D)** spinal cord and **(E)** lungs and liver harvested 3 or 4 weeks after transduction with BI30-CAG-HRP, BI30-Cdh5-HRP or Php.eB-Cdh5-HRP at the indicated viral titres. Transgene expression is visualised through HA-tag (cyan), vasculature is visualised by CD31 (red) and nuclei are labeled by DAPI (blue). Magnification 40x, scale bar 30 µm. In the brain and spinal cord, all conditions tested show dose-dependent vascular coverage with unspecific HRP expression only in Php.eB-Cdh5-HRP. Transgene expression is absent from the peripheral vasculatures. **(F)** Representative whole brain images validating *in situ* cell surface labeling of the brain vasculature in 200 µm thick slices in controls (vehicle+H₂O₂, vehicle-H₂O₂, AAV-H₂O₂) and AAV reaction (AAV+H₂O₂) conditions. HRP-mediated biotinylation is visualized by streptavidin (green) and vasculature is labeled by CD31 (red). Biological replicates per condition: AAV, reaction n=19; Reaction ctrl n=22; Transduction ctrl n=10. Magnification 40x. Scale bar: 2mm **(G)** High-resolution confocal images and quantitative line-profile analyses depicting spatial segregation between the biotinylated endothelial surfaces (streptavidin in green, CD31 in red) and smooth muscle actin (SMA in cyan).

**Supplementary Figure 3.**
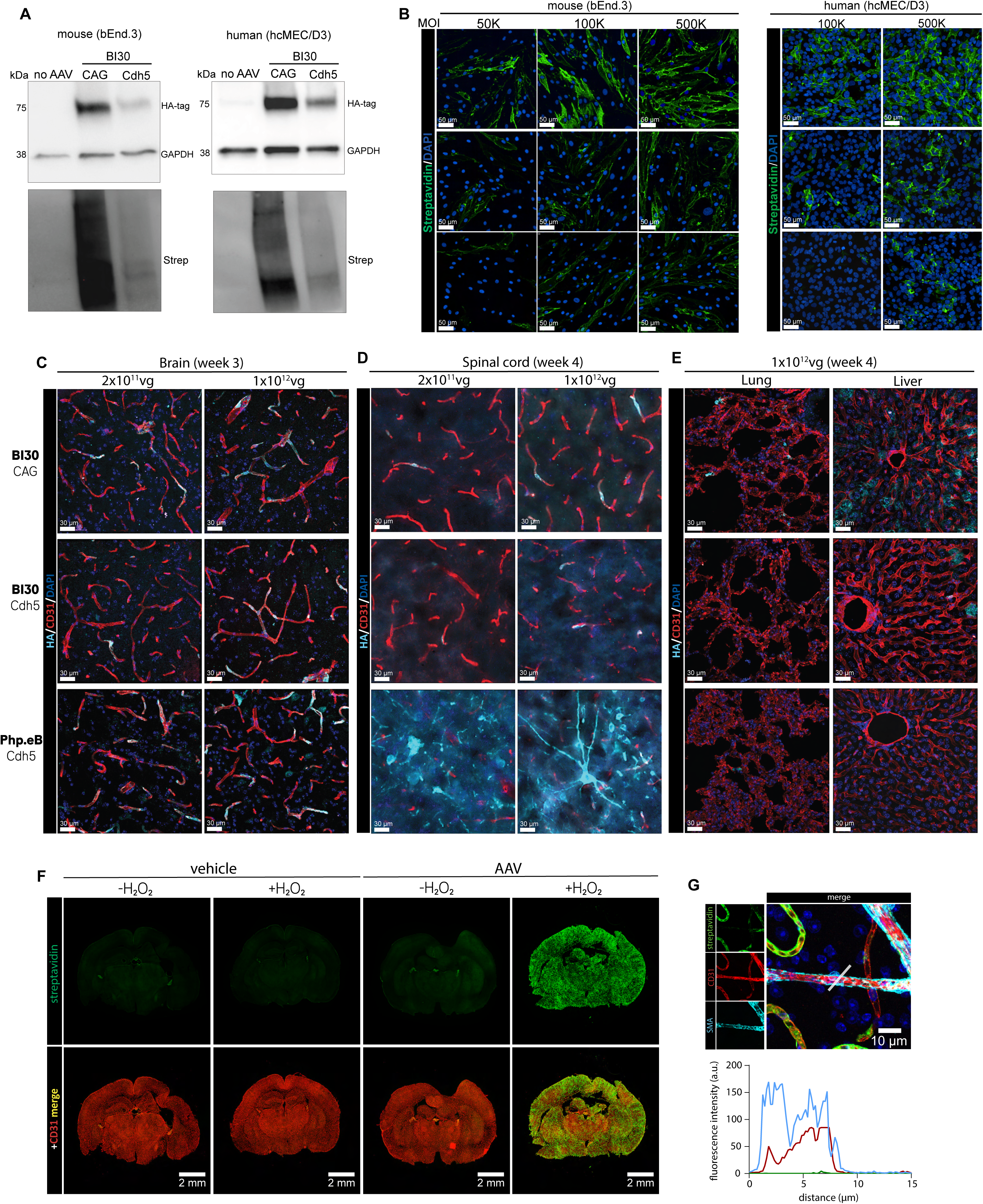
Validation of the enrichment and biotinylation of peripheral endothelial cells (accompanies Figure 5) **(A)** Flow cytometry analysis showing from left to right, the percentages of CD31+ lung endothelial cells in whole lung single cell suspension and after magnetic-activated cell sorting (MACS), the number of CD31+ lung ECs in whole tissue and after single or double MACS, and biotinylation of MACS-enriched fraction as detected by streptavidin. **(B)** Flow cytometry analysis showing from left to right, the percentages of CD31+ liver endothelial cells in whole liver single cell suspension and after magnetic-activated cell sorting (MACS), the number of CD31+ liver ECs in whole tissue and after single or double MACS, and biotinylation of MACS-enriched fraction as detected by streptavidin.

